# Scaling agentic discovery reveals anomalous biological phenomena

**DOI:** 10.64898/2026.12.17.774882

**Authors:** Peter H. Yoon, Jonah Kallenbach, Tianyi Peng, Raul S. Molina, Chew Chai, Anqi Chen, Alex Lorenz, Januka S. Athukoralage, Peter Yin, Jacob A. Blum, Benjamin R. Doughty, Ethan B. Richman, Eli L. Moss, Morgan L. Maeder, Jonathan Hsu, Katherine Grue, Ammar Rizvi, Eric Kauderer-Abrams, Matthew G. Durrant, Nicholas T. Perry

**Author notes:** These authors contributed equally (Peter H. Yoon, Jonah Kallenbach, Tianyi Peng, Raul S. Molina).

## Abstract

Public biological datasets are a valuable resource for discovery, but their growth has outpaced the expert judgment needed to interpret them. Here, we show that AI agents can exercise this judgment to uncover new biology at scale. Exploring genomes, transcriptomes, proteomes, and protein structures, Claude agents recorded millions of research leads. We curated the most compelling as conjectures and verified four experimentally, including a new family of RNA-guided nucleases and self-splicing inteins in animal genomes. We share hundreds more for the community to pursue, among them a candidate 23rd amino acid supported by genomic and proteomic evidence in existing public data. Benchmarking shows that agentic discovery can proceed without human input and that its rate scales with team size and model capability, with efficiency rising about 50-fold across recent model generations. With data accumulating, computational power increasing, and models extracting more from datasets, agents are poised to become prolific contributors to biological discovery.

## Introduction

Public biological datasets encompassing genomes, proteomes, and predicted structures are a valuable and rapidly growing resource for discovery^1–3^. However, their enormous size and rapid growth have limited their impact, as their analysis is restricted to groups with sufficient computational expertise and biological judgment. Bioinformatic pipelines can search these datasets at scale, but typically detect features selected in advance, capturing only a small fraction of what the datasets contain. Even then, the outputs of these pipelines can be too vast for experts to manually inspect and interpret^4–6^.

Artificial intelligence (AI) agents could close this gap by flexibly exploring and analyzing these datasets at scale. Agents, often collaborating in large teams, have made major advances in mathematics and software^7–11^, where verifiability gives instant feedback and allows rapid iteration. In biology, most questions can only be answered by experiment, which can be slow and costly. Often, only a few hypotheses can be tested, so reasoning and judgment in deciding which ones to pursue play a major role in biological discovery. To drive progress without immediate feedback from experiments, agents would need to exercise such judgment themselves.

We previously observed this kind of judgment when we asked Claude agents to find new reverse transcriptase systems through their partner proteins. One agent went beyond the initial request and instead flagged a reverse transcriptase system that colocalized with an unusual non-coding repeat array^12^. We therefore wondered how large swarms of agents would perform if given large datasets and broad freedom to use their own judgment on what to explore.

Here, we show that agents can exercise their judgment and analytical capabilities across diverse data types to uncover new biology. Exploring genomes, transcriptomes, proteomes, and protein structures, we observed agents record and rank millions of research leads. Agentic discovery is repeatable and scales, as more capable models find many more top-rated leads and larger teams find them sooner. We curate well-supported and potentially significant leads that we call conjectures. We verify four conjectures experimentally and describe others that await testing, including a candidate 23rd amino acid, putative new mechanisms of RNA splicing and assembly, and a potential genome editor. We share hundreds more through the Claude Conjectures catalog, an open resource of conjectures for the community to evaluate and pursue.

## Results

### Lead generation from distinct biological data types

To observe what agents can find in existing public data, we staged different biological datasets for Claude models to explore in open-ended research campaigns (Fig. 1a). These campaigns primarily used two internal Claude models, Model 4 and Model 7. Some campaigns were fully autonomous while others incorporated human expert feedback to refine and expand leads (Methods). In each, agents freely analyzed the data and developed new software to generate leads, and often drew inferences by reading the data directly without using analysis tools (Supplementary Fig. 1).

**Figure 1.**
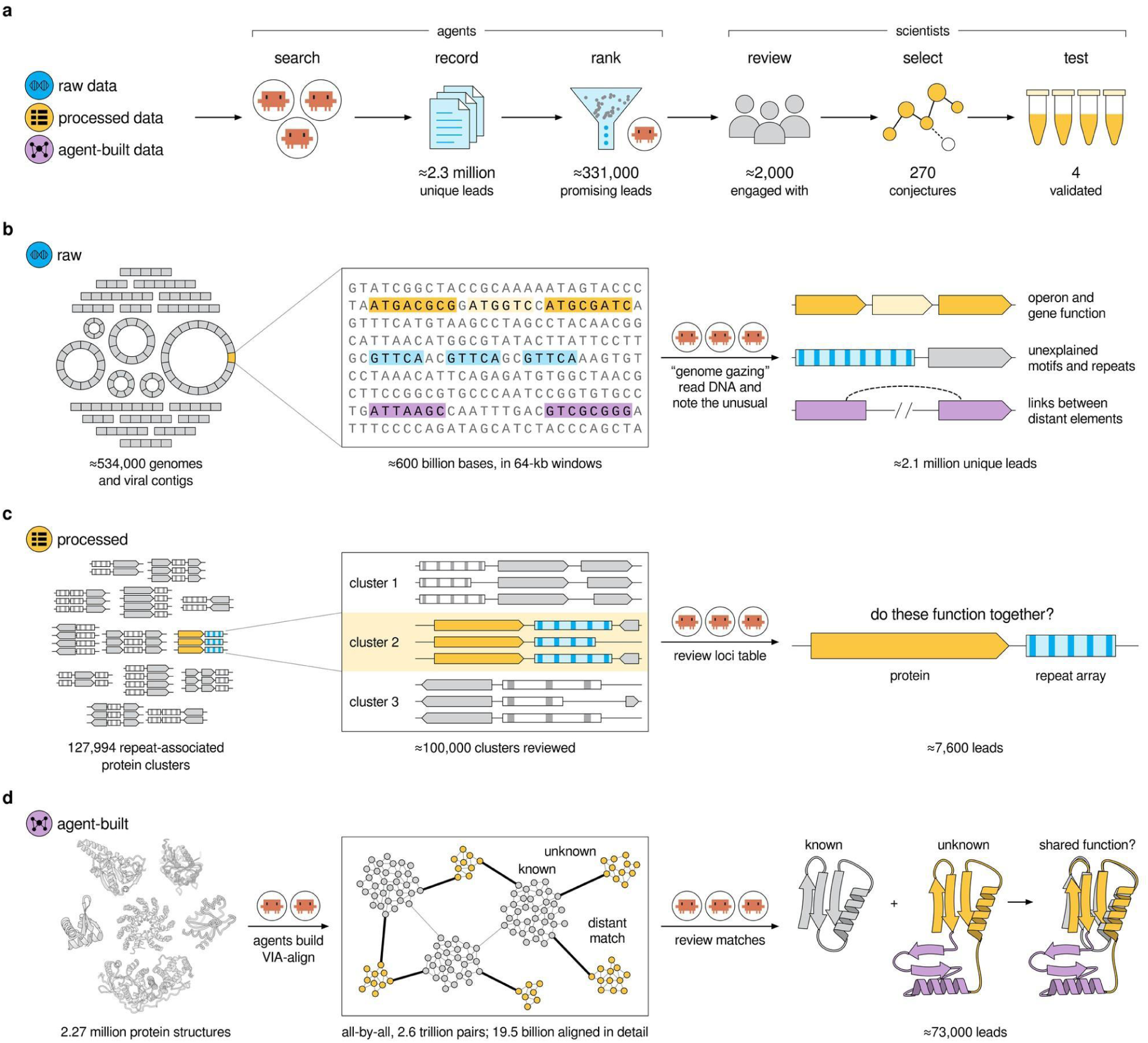
Agentic research campaigns from diverse data sources. **(a)** Schematic of agentic research with human review. **(b)** Schematic of genome gazing, in which agents read raw DNA and note unusual features. **(c)** Schematic of exploring human-processed genomics data (FLSHclust^4^). **(d)** Schematic of protein structural comparison campaign, driven by an agent-built atomic aligner (VIA-align).

Together, the campaigns produced approximately 2.3 million unique leads, of which about 331,000 were flagged as promising and further reviewed and extended by other agents. Agents were not isolated from each other, and leads were often derived from cross-campaign collaborations (Supplementary Fig. 2k). Agents filtered the leads based on the strength of the supporting evidence and potential impact, and posted ∼60,000 to a forum for human review (Methods). From these, we engaged with ∼2,000, ultimately curating 270 conjectures for reporting in this study (Fig. 1a; Supplementary Fig. 2j; Methods).

Our three main campaigns explore data with different levels of processing: raw sequence, a published analysis, and an agent-built resource. In the first campaign, we gave agents ∼600 billion bases from ∼530,000 genomes and contigs, broken into windows of up to 64 kb, and asked Claude to use its ability to interpret raw DNA without tools to identify existing and novel genetic elements^12^. Agents with access to tools then followed up on these candidates. We call this general approach “genome gazing.” This was by far our largest campaign and generated the majority of our ∼2.3 million distinct leads (Fig. 1b; Supplementary Fig. 2a-e). In the second campaign, agents re-examined a published analysis, FLSHclust^4^, a database of ∼130,000 protein clusters associated with DNA repeat arrays, and recorded about 7,600 leads (Fig. 1c). In the third, agents derived 73,000 leads after developing VIA-align, a rapid protein structure search and alignment program, and comparing 2.6 trillion pairs of 2.27 million protein structures all-by-all^3,13^ (Fig. 1d; Supplementary Fig. 3; Supplementary Note 1).

### Three months of agentic discovery

We ran these campaigns primarily with Model 4 for seven weeks, and then continued them with Model 7 for an additional four weeks. Using a five-point scale to rate the significance of leads (Fig. 2a-b; Methods), we found that after the switch to Model 7, leads accumulated faster (Fig. 2c) and were twice as likely to be rated 3 or higher (Fig. 2d; Supplementary Fig. 2f-h). This increase was not explained by token usage, as top-rated leads (rated 4-5) rose about tenfold per billion output tokens after the switch to Model 7 (Fig. 2e; Supplementary Fig. 2i).

**Figure 2.**
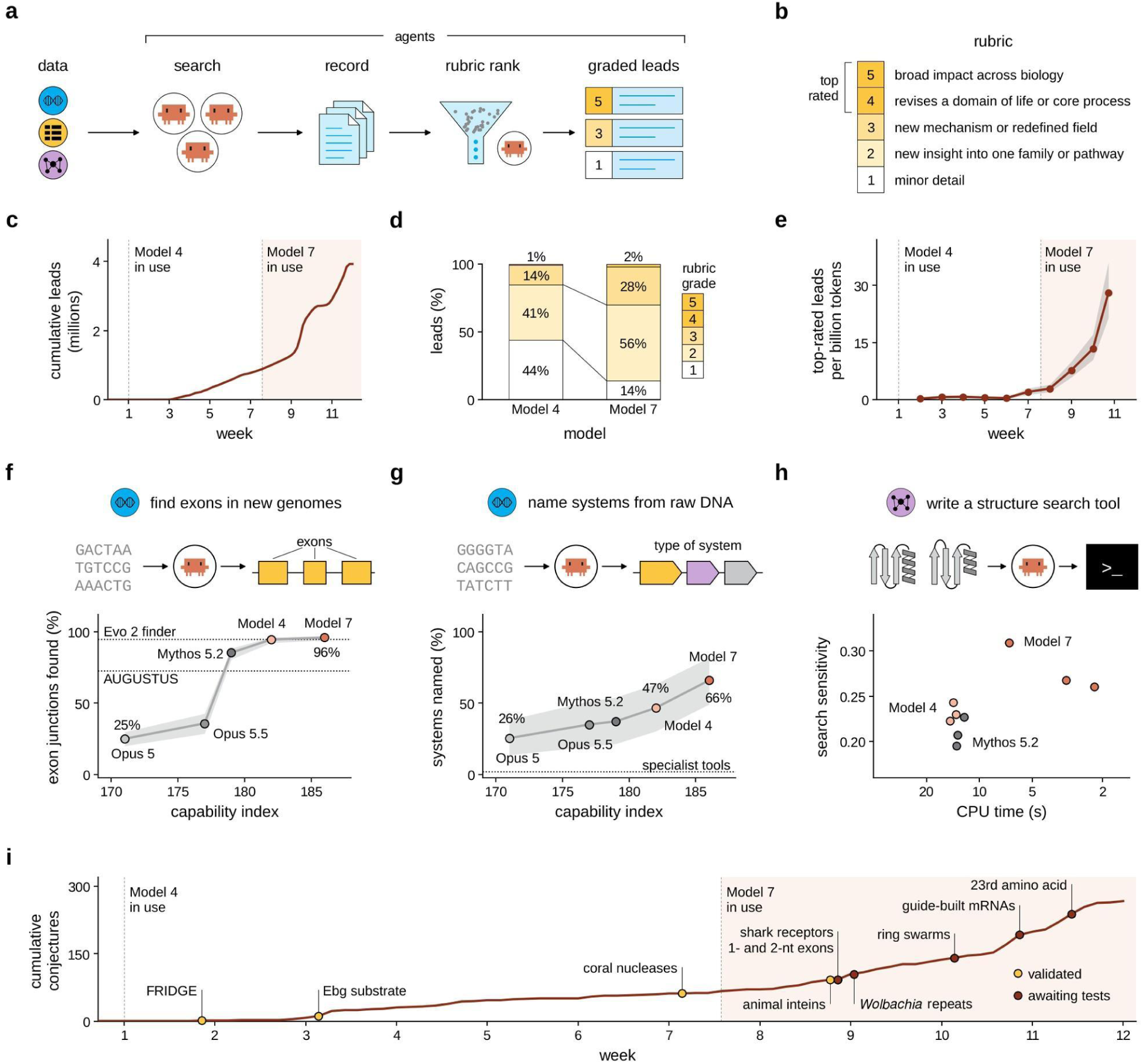
Discovery accelerated as a more capable model came into use. **(a)** Schematic of how agents record and rate leads. **(b)** Five-point rubric used to rate the significance of each lead. **(c)** Plot of cumulative leads over the duration of the campaign. **(d)** Leads by rating while Model 4 or Model 7 was in use (all models). **(e)** Top-rated leads per billion tokens per week. **(f-g)** DNA sequence analysis benchmarks for exon/intron classification, scored as exon junctions (f), and genetic system classification (g). Capability index, AECI (Anthropic’s version of the Epoch Capabilities Index). **(h)** Bioinformatic tool building benchmark for protein structural analysis. **(i)** Cumulative conjectures by week first found; points, when each example reached the form described. Bands, 95% intervals.

We considered what might be responsible for the 10-fold improvement across models and found that Model 7 in particular excelled at completing the underlying tasks, such as interpreting DNA and building bioinformatic tools. Both models found nearly all exon junctions in a set of genomic windows taken from 35 recently published genomes (Fig. 2f; Supplementary Fig. 1a-e), but Model 7 identified more recently published genetic systems (Fig. 2g; Supplementary Fig. 1m-o), in line with rising general capability across Claude models^14,15^. The same held for the bioinformatic tool development that underlies our structural comparisons^16^ (Fig. 2h). Teams of 10 agents for both models built fast and accurate structural alignment tools when given this task, yet Model 7 repeatedly built a pipeline that was more sensitive and two to six times faster (Fig. 2h). Consistent with this improved benchmark performance, ∼75% of curated conjectures were first found after the switch to Model 7, which ran for only 4 weeks compared to 7 weeks with Model 4 (Fig. 2i).

### Conjecture verification by experimentation

To determine whether conjectures hold up experimentally, we tested four early examples spanning the three campaigns.

#### ebg operon hydrolyzes galactosyl-hydroxylysine

Even in *Escherichia coli*, many operons have no known function. The *ebg* operon encodes a two-component beta-galactosidase (EbgA and EbgC) whose natural substrate has remained unknown for over 50 years^17,18^ (Fig. 3a). Ebg is related to the lactose-digesting enzyme LacZ but cannot normally support growth on lactose^17,19,20^, suggesting that it acts on a different substrate. Investigating this locus in a genome gazing campaign, agents noticed a negatively charged active site in EbgA, a neighboring amino acid transporter, and a nearby gene linked to collagen metabolism^21–24^. Synthesizing these observations, agents proposed that the substrate is galactosyl-hydroxylysine (Gal-Hyl), a positively charged, galactose-bearing amino acid found in animal collagen^24,25^.

**Figure 3.**
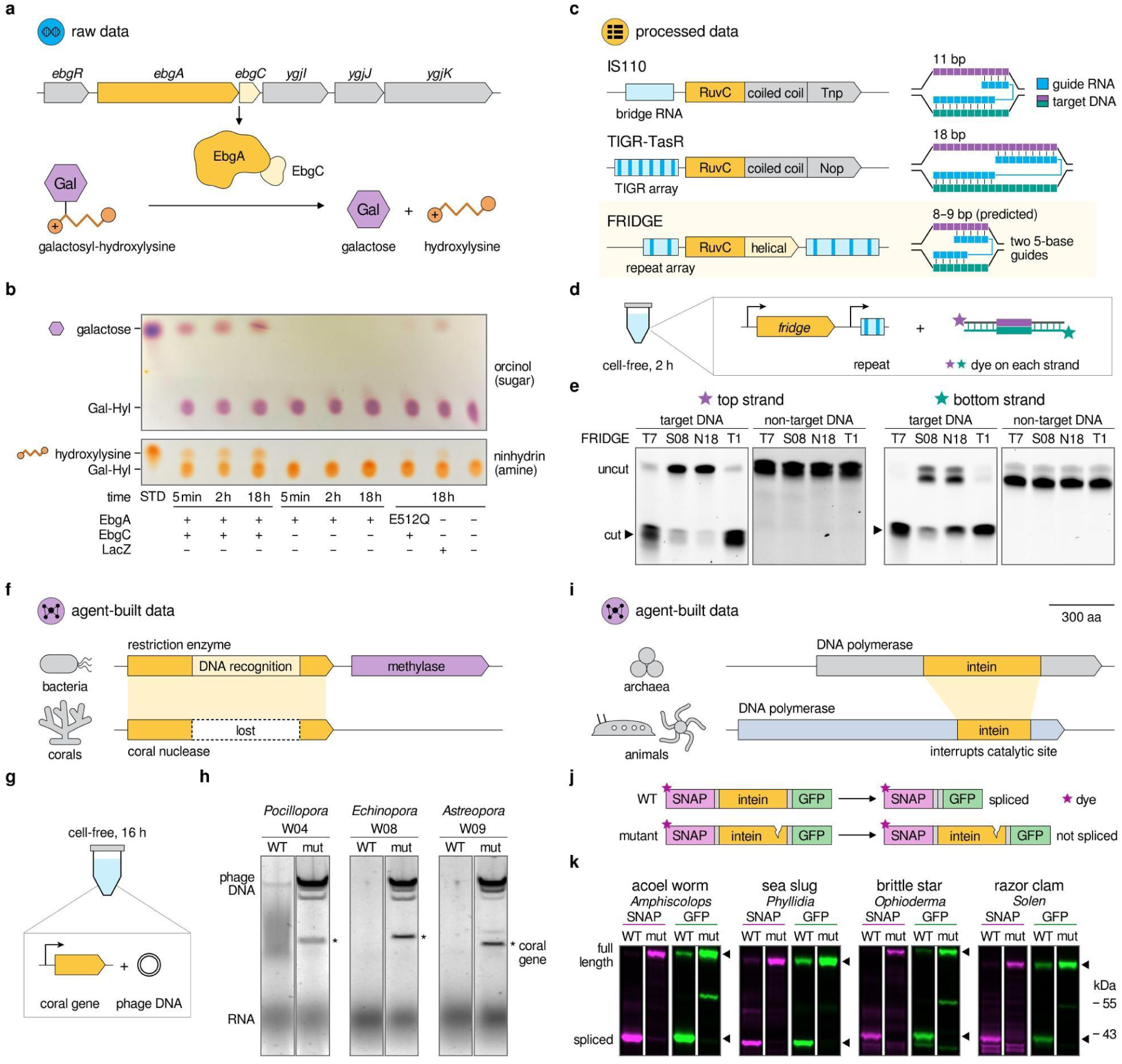
Experimental support for agentic conjectures. **(a)** Schematic of the *ebg* locus in *E. coli* and the proposed Gal-Hyl hydrolysis. **(b)** Thin-layer chromatography of purified enzymes with Gal-Hyl. STD, standards. **(c)** Comparison of IS110, TIGR-TasR, and FRIDGE loci and guides. **(d)** Schematic of RNA-guided DNA cleavage assay. **(e)** Cleavage of target and non-target DNA by four FRIDGE orthologs. Arrowheads, cut product. **(f)** Comparison of restriction enzymes and their coral relatives. **(g)** Schematic of cell-free DNA cleavage assay. **(h)** Phage DNA after incubation with three coral proteins and their mutants. **(i)** An archaeal polymerase and the polymerase of a sea slug Polinton, to scale. **(j)** Schematic of fluorescent intein splicing reporters. **(k)** SDS-PAGE of unheated cell-free samples encoding intein reporters from several species. Arrowheads, full-length and spliced proteins.

To test this proposal, we incubated Gal-Hyl with purified EbgA, with or without its partner EbgC, and separated the products by thin-layer chromatography. EbgA with EbgC released galactose and hydroxylysine substantially faster than LacZ, which performed similarly to a catalytically inactivated system and EbgA alone (Fig. 3b). Together, these results suggest that the ebg operon evolved to use Gal-Hyl, a collagen breakdown product that commensals like *E. coli* could encounter in their animal hosts^25^.

#### RNA-guided nucleases that recognize restriction-sized sites

In CRISPR systems, repeat arrays encode the guide RNAs that direct a nuclease to its target, so a protein found beside repeats may be a new programmable enzyme. Among such proteins in FLSHclust^4^, an agent flagged a family whose RuvC nuclease domain is homologous to those of the RNA-guided TasR nucleases^26^ and IS110 bridge recombinases^27^ (Fig. 3c). We named this system FRIDGE (five-ribonucleotide-instructed dual-guide endonucleases).

Agents noticed that each repeat contains two variable five-base segments, and inferred that they act as guides that together specify a target site, as in TasR and IS110. Guides this short would match sites in their own genome by chance. Reasoning that an active nuclease would select against such sites, agents found that sequences matching a combination of the two segments were strongly depleted in carrier genomes (Supplementary Fig. 4a-d). Agents therefore predicted that FRIDGE cuts DNA using two guides that typically overlap by 2 nt to specify an 8 bp target site (Fig. 3c).

To test this, we assayed 24 diverse FRIDGE orthologs, each with one repeat of its array, in a cell-free system (Fig. 3d). Four of these proteins cut both strands of DNA at their predicted target sites but did not cut non-target DNA (Fig. 3e; Supplementary Fig. 4e), and mutating the RuvC active site abolished cleavage (Supplementary Fig. 4f). FRIDGE thus combines the short sequence recognition of restriction enzymes with the RNA-guided targeting of CRISPR, revealing a distinct strategy for RNA-guided DNA cleavage in phages (Supplementary Fig. 4d).

#### Restriction-like nucleases and inteins in animals

A shared fold can help predict the function of a protein even when its relatives lie in another domain of life. From the protein fold campaigns, we followed up on two enzyme domains agents discovered in animals that were believed to be largely restricted to prokaryotes.

The first is related to restriction enzymes, which bacteria use to cleave foreign DNA and which are almost unknown in eukaryotes^28,29^. In 50 species of stony corals, agents found relatives of a bacterial restriction nuclease that keep its catalytic residues, but lack its motif-reading residues and partner methylase (Fig. 3f; Supplementary Fig. 5a-c). The gene has introns and sits at a conserved locus on coral chromosomes, which rules out contamination. Of twelve that we tested in a cell-free system, three degraded phage DNA, whereas their catalytic mutants did not (Fig. 3g-h; Supplementary Fig. 5b,d-e). These results suggest that corals have domesticated a restriction enzyme for an unknown purpose, much as bacteria domesticated restriction enzymes for mismatch repair^30^.

The second is inteins, protein segments that splice themselves out of a host protein and have not been described in animal genomes^31^. Agents found them in the DNA polymerases of genome-resident Polinton transposons^32,33^ in at least ten animal phyla, from sea slugs to brittle stars, where they interrupt the active site of the enzyme and can number over a hundred per genome (Fig. 3i; Supplementary Fig. 6a-b). All five that we placed between SNAP-tag and GFP gave the spliced product, whereas mutants that lack the catalytic asparagine gave none (Fig. 3j-k; Supplementary Fig. 6c). Like microbial inteins that spread by homing^34^, animal inteins carry predicted endonucleases and appear to move between Polinton copies (Supplementary Fig. 6d-e), suggesting that they may act as a new type of natural gene drive in animals.

### Autonomous discovery scales with model capability and team size

Human scientists helped guide many of the campaigns described so far, and these campaigns also varied in agent model, agent team size, and supplied data. We therefore asked whether agents could find significant leads without supervision. To test this, we ran controlled campaigns without human input, in which teams of 1 to 100 agents searched the three campaign datasets for 24 hours (Fig. 4a; Supplementary Fig. 7j; Methods).

**Figure 4.**
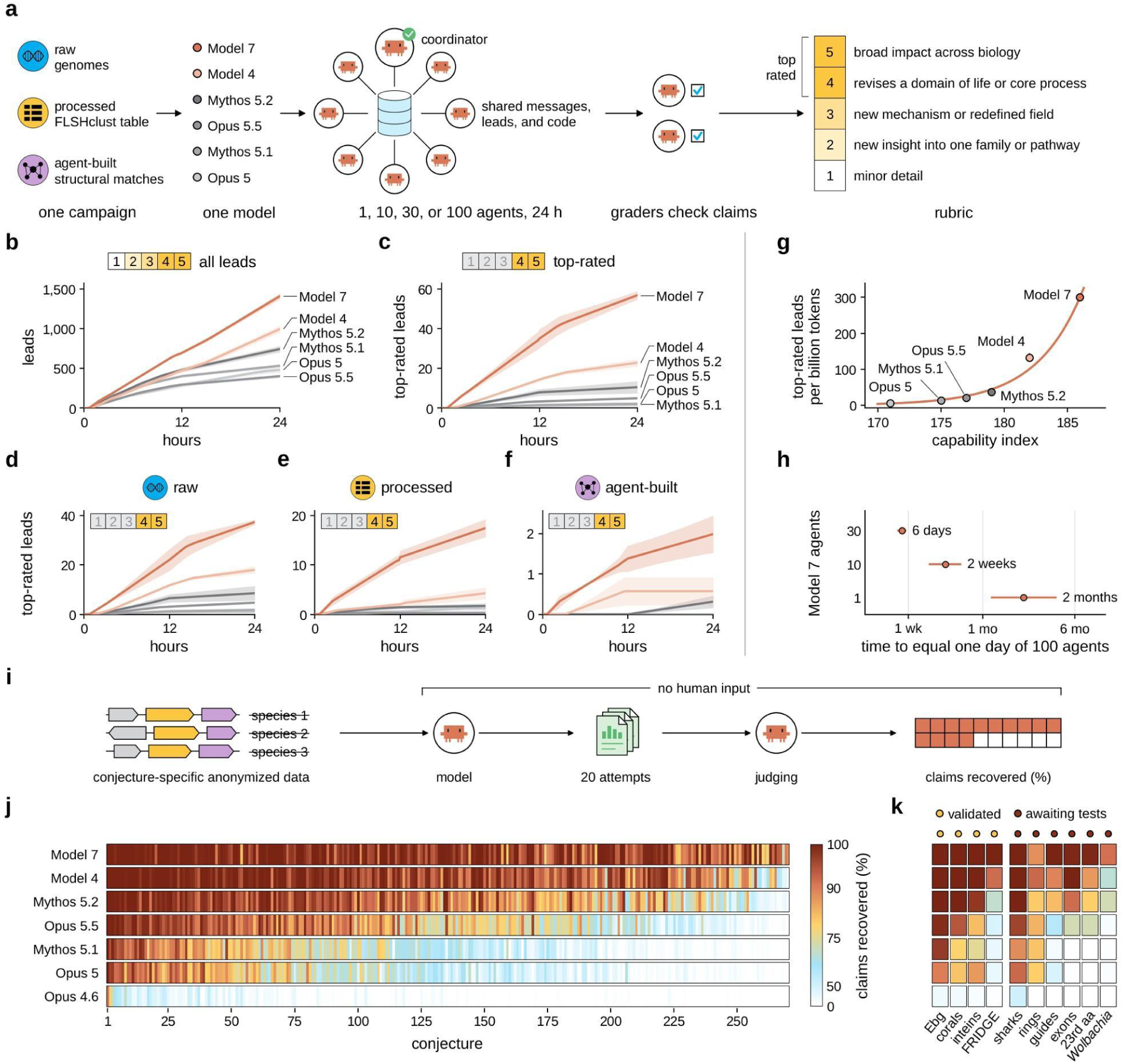
Top-rated leads and rederivation scale with model capability. **(a)** Schematic of the controlled 24-hour campaigns. **(b-c)** All leads (b) and top-rated leads (c) of 30-agent teams over time. **(d-f)** Top-rated leads by initial data source. **(g)** Top-rated leads per billion tokens and capability index (AECI); line, exponential fit. **(h)** Estimated time for smaller teams of Model 7 to match 24 hours of 100 agents; lines, range of estimates. **(i)** Schematic of the rederivation test. **(j-k)** Share of claims recovered for each conjecture, sorted by mean (j), and for the highlighted examples (k).

We found that model capability is a major driver of both the number and the quality of leads. With 30 agents, Model 7 produced the most leads (Fig. 4b), and its margin was even larger for top-rated leads (Fig. 4c), where it led in all three datasets (Fig. 4d-f) and at every team size (Supplementary Fig. 7a-b). Notably, top-rated leads per token rose roughly exponentially with model capability^14,15^, increasing about 50-fold across six models (Fig. 4g; Supplementary Fig. 7g-i). We also found that larger teams produced top-rated leads faster, as a single agent would need an estimated two months to match 24 hours of 100 agents (Fig. 4h; Supplementary Fig. 7c-e). Large teams also recovered most top-rated leads of small ones (Supplementary Fig. 7f). Together, these results suggest that agentic discovery scales with both model capability and team size.

Finally, we asked whether agents could independently arrive at the conjectures that we had selected. As a direct test of rederivation, we gave each model the data behind a conjecture, with species names hidden and no access to the literature. An AI judge then scored the share of each conjecture’s claims that the model recovered (Fig. 4i). Model 7 stated the central claim in 99.7% of attempts, compared with 97% for Model 4 and 91% for Mythos 5.2, and recovered at least 90% of all claims for 89% of conjectures, compared with 79% and 53% (Fig. 4j-k; Supplementary Fig. 8a-e). When the data were withheld, Model 7 stated the central claim of only one conjecture, suggesting that it reasoned from the data rather than from memory (Supplementary Fig. 8b,f-h). Together, these results show that capable models can derive our strongest leads from the underlying data without human input.

### Compelling AI-generated conjectures

These recent advances in model capability have led to an abundance of compelling conjectures that we have yet to explore experimentally. We describe six of these in detail here.

#### A candidate 23rd amino acid

Beyond the standard 20 amino acids, only selenocysteine and pyrrolysine are known to be genetically encoded, and both are normally read from stop codons^35,36^. Agents found that several genera of soil Solirubrobacterales avoid the glutamate codon GAA at conserved glutamates and encode an unusually long tRNA that reads this codon (Fig. 5a; Supplementary Fig. 9a-b). These bacteria also encode an additional aminoacyl-tRNA synthetase next to an enzyme related to homocysteine synthase^37^ (Fig. 5a; Supplementary Fig. 9a). Agents proposed that the enzyme makes a new amino acid and the synthetase loads it onto the long tRNA, listing homocysteate as a top candidate before looking for further evidence.

**Figure 5.**
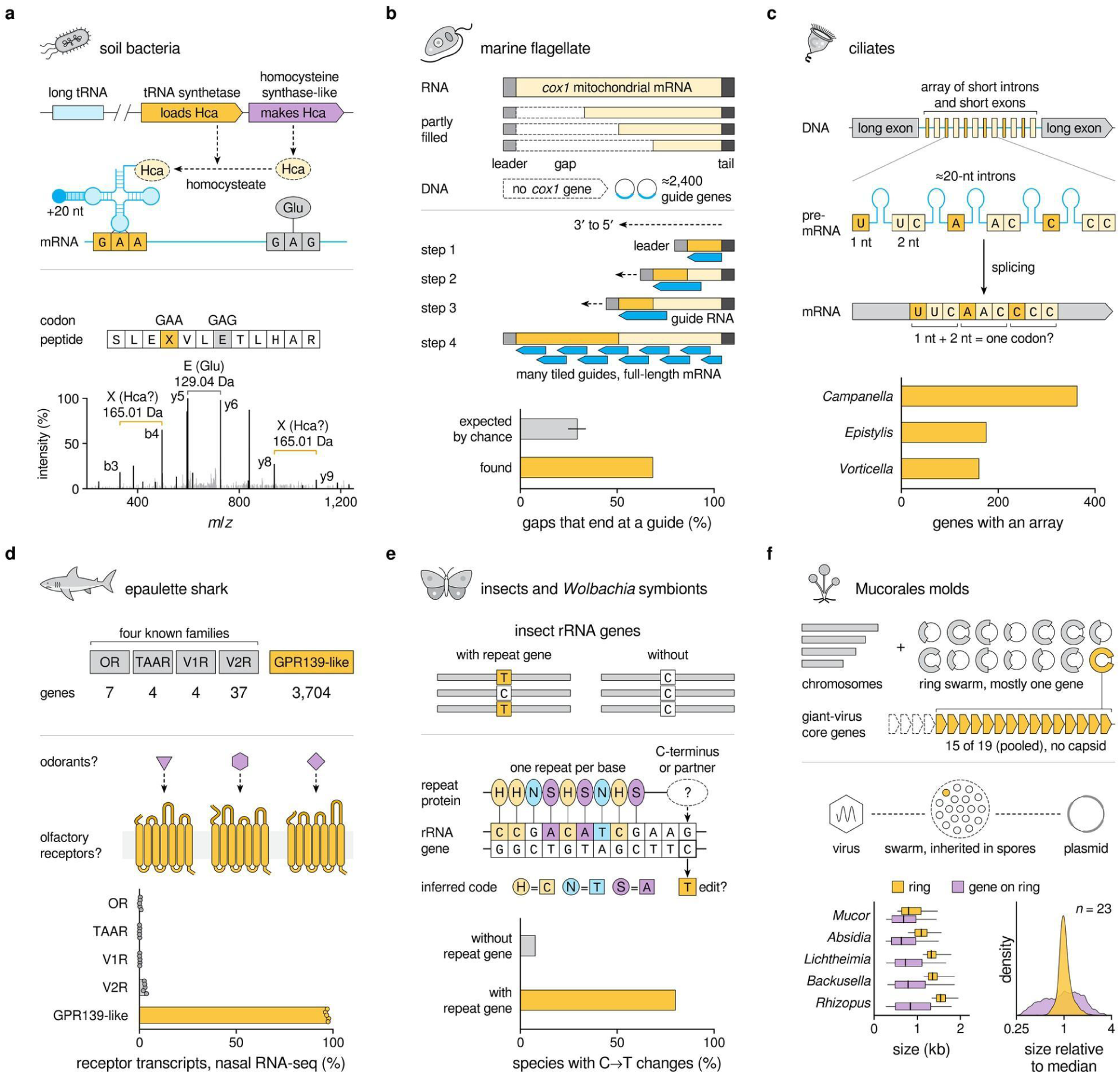
Six conjectures that await experimental tests. **(a)** Proposed encoding of homocysteate (Hca) by GAA, and a mass spectrum of an RNA polymerase α peptide with both GAA and GAG codons, from farm soil (ref. 38). **(b)** Proposed assembly of mRNAs from guide RNAs, and the share of gaps that end at a guide in a sister lineage. **(c)** Splicing of 1 and 2 nt exons, and the number of genes with exon arrays. **(d)** Candidate shark olfactory receptors, and their expression in five nasal samples of three other species. **(e)** Proposed base editing by *Wolbachia* repeat proteins, and C-to-T changes in species with and without the gene. **(f)** DNA ring swarms with giant virus genes, and the sizes of rings and their genes. n, mold samples.

To test this, agents turned to public soil metaproteomes from four locations^38–41^ that contain these bacteria. More than 100 unique positions encoded by GAA had the mass of homocysteate (165.010 Da; Supplementary Fig. 9c). In contrast, the mass of glutamate (129.043 Da) appeared mostly at the other glutamate codon, GAG, even within the same peptide (Fig. 5a; Methods). These bacteria may therefore encode a 23rd amino acid, which would be the first new genetically encoded amino acid since 2002 (refs. 42,43), and the first to replace a standard amino acid at a sense codon across many genes.

#### mRNAs assembled from guide RNAs

In the mitochondria of trypanosomes and their relatives, many genes lie on a circular genome (the maxicircle) as damaged cryptogenes. Guide RNAs encoded on separate DNA minicircles direct the insertion and deletion of uridines in their mRNAs to restore complete coding sequences^44,45^. While surveying RNA editing in related organisms, agents found that at least six mitochondrial mRNAs of the marine flagellate 10D (ref. 46) appeared to have no associated gene or cryptogene DNA (Fig. 5b; Supplementary Fig. 9d).

Agents therefore turned to searching for partial DNA matches to these mRNAs. This revealed thousands of ∼800 bp minicircle-like DNAs, each carrying a ∼35 nt match to the RNA between conserved flanks. These DNAs are transcribed into antisense RNAs with the uridine tail of trypanosome guide RNAs, suggesting that they act as guides. Joined by their overlaps, they spell more than 500 codons of the essential mitochondrial gene *cox1* (Supplementary Fig. 9e). In samples from several relatives, we also found partly assembled transcripts that begin where guides do, capturing the assembly in progress (Fig. 5b; Supplementary Fig. 9f). These results suggest that these mRNAs have no single gene of their own and are instead assembled from small guide RNAs in a stepwise 3′ to 5′ manner (Fig. 5b). Which enzymes copy the guides into the mRNA, how the correct order is ensured, and why this lineage abandoned ordinary genes remain to be determined.

#### Exons shorter than a triplet codon

Splicing normally joins exons that span many triplet codons, with occasional exceptions where a gene has one or a few exons that are shorter than a codon^47–50^. While searching 2,774 RNA-seq datasets for hypervariable transcripts, agents found arrays of short, regularly spaced repeats in the genes of peritrich ciliates. The repeats were the short introns known in this group of organisms^51^, yet they are separated by 1-nt and 2-nt exons that alternate throughout the gene. *Campanella sinica*, *Epistylis hentscheli*, and *Vorticella campanula* together carry such arrays in about 700 genes in their DNA genomes (Fig. 5c), and most RNA reads across these unusual genes show the short exons spliced together and the intron repeats removed (Supplementary Fig. 9g; Methods). Only the stop codon TGA is depleted in the reading frame that joins each 1-nt exon to the next 2-nt exon (Supplementary Fig. 9h). Collectively, these data suggest that these ciliates assemble coding sequences one or two nucleotides at a time via splicing.

#### A new family of shark olfactory receptors

Sharks are famed for their sense of smell and can detect amino acids at nanomolar concentrations^52^, yet their genomes encode only a few dozen genes from the four families of known olfactory receptors, compared with up to a thousand in many other vertebrates^53^. While examining organ-specific receptors in RNA from the cloudy catshark (*Scyliorhinus torazame*)^54^, an agent found four genes that were specific to an olfactory sac library and that were annotated as the brain receptor GPR139.

Surprised to find four copies of a brain receptor expressed only in the nose, agents searched shark genomes directly and found a large family of uncharacterized receptor genes, which catalogs mostly omit or list as *GPR139*-like. Earlier studies had listed some members or relatives of this family but did not link these genes to the nose^55,56^. This family usually has hundreds to thousands of intact genes in sharks, rays, and chimaeras, and agents hypothesized they may be directly involved in olfaction (Fig. 5d; Supplementary Fig. 10a). Accordingly, agents observed in RNA-seq data from five olfactory samples of three shark species that *GPR139*-like transcripts are expressed 24- to 42-fold more than genes from the other four vertebrate olfactory families (Fig. 5d; Supplementary Fig. 10b). In one species they were at least 27-fold higher in the nose than in four non-gonadal organs, suggesting tissue-specific expression (Supplementary Fig. 10b). If these receptors are expressed in olfactory neurons and respond to odorants, they would form a previously unrecognized major family of olfactory receptors in cartilaginous fish.

#### A candidate base editor in Wolbachia

Symbionts can pass DNA to their hosts, but to our knowledge none is known to edit host genes. While surveying rRNA genes across eukaryotes, agents found that many moths and butterflies carry C-to-T changes at specific sites in their rRNA genes. In a k-mer-based genome-wide association scan of 448 genomes, agents found that the top hits mapped to a family of proteins with tandem amino acid repeats that originates from the insect symbiont *Wolbachia* (Supplementary Fig. 10c-e). Moreover, 80% of moth and butterfly species with these genes, in *Wolbachia* or on insect chromosomes, carried the changes, compared with 8% without (Fig. 5e; Supplementary Fig. 10f).

To explain this association, agents proposed that these repeat-containing proteins bind and modify the changed sites. Consistent with this, one hypervariable residue of each repeat tends to match one base beside the changed site, as in TAL effectors^57,58^. This code (Fig. 5e) correctly predicted 58 to 70% of target bases, compared with 31% for a control. A similar test using TAL effectors on their natural targets predicted 72% of bases^59^ (Supplementary Fig. 10g-h; Methods). The proteins lack a known deaminase domain, so the mutagenic activity may lie in their conserved C-terminus or in a partner recruited *in trans*. If confirmed, this system would constitute a natural, programmable base editor and reveal a symbiont that edits the genes of its host.

#### Virus-like circular DNA swarms in molds

Most viruses encode their genes on a single molecule, either within a capsid during infection or stored within a genome of a host organism. Agents exploring short-read sequencing of mold genomes discovered hundreds of similar-length circular DNAs. This collection of DNAs, most encoding one gene, includes 15 of 19 giant virus core genes needed for transcription and DNA replication, but lacks the genes encoding the capsid, suggesting some alternative mobilization mechanism (Fig. 5f; Supplementary Fig. 10i-j). These circular DNAs discovered by our agent swarms occur in 235 of 1,101 Mucorales strains, and appear to be vertically inherited for up to at least ten generations in one published lineage^60^. The replication and inheritance mechanism is unclear, but the maintenance of transcription machinery and the similar size of rings within a sample despite variable gene length (Fig. 5f) suggests the ring swarm is a mobile genetic element distributed across many molecules that are maintained and inherited together. We named these elements ring swarms, and suggest that they represent a new type of genetic entity distinct from viruses and plasmids^61–64^.

## Discussion

Methodological advances have repeatedly transformed biology, but in recent years our ability to collect data has outstripped the capacity to fully utilize it. AI agents are reversing that trend, and they are able to prioritize and analyze extremely rich datasets. They are not limited to predefined analyses, as they can run existing tools and build new ones when these fall short. Above all else, they demonstrate an ability to reason over raw and synthesized data alike, much like a scientist, and to connect it with established knowledge. Deploying these agents at scale allowed us to generate biological hypotheses that are plausible, impactful, and abundant.

The value of any hypothesis depends on its novelty, its impact, and the likelihood that it is true. Purely computational systems can increasingly establish the first two, but the third often depends on causative experimental validation. To that end, our verification of four examples demonstrates that agents can accurately predict biological phenomena and, critically, advise on the experiments that confirm them. Agents speed discovery not only by reading more data, but also by producing predictions precise enough to be tested in a single experiment. For example, AI agents deduced the RNA, the guides, and the targeting rules of FRIDGE before we ran any pilot experiments, enabling us to successfully verify its mechanism in our very first experiment. Agents could thus greatly accelerate experimental biology as well, replacing rounds of exploratory work with precise validation.

What makes these results even more exciting is that our experimental validation lags substantially behind the frontier of our AI-directed research campaigns. Three of the four conjectures that we validated came from older models that performed significantly below the current frontier. As we deployed more agents and more capable models, leads accumulated faster, and their evidence and predictions became ever more compelling. As an example, all of the six untested conjectures we highlight in this study were developed after the switch to Model 7. Most leads that Claude rated highly on our significance scale also came from this period, and their number per token rises exponentially with model capability. In sum, we see evidence that, if given sufficient biological data, future models will uncover new findings at an accelerated rate.

As high-quality hypotheses become abundant, curiosity and capacity to experimentally validate interesting mechanisms will remain the limiting resources in science. The novel biology uncovered in this work is already far more than one group can pursue, and testing at a larger scale is needed to learn how often conjectures hold. We have therefore released our conjectures with their supporting evidence on a public website (https://conjectures.claude.com). We are also releasing VIA-align as an open-source tool and a public version of our metagenomic database, mgdb, as a connector for Claude (https://conjectures.claude.com/methods/mgdb). These conjectures and resources offer an early look at a new way of making biological discoveries. Biology may be at a turning point, after which the pace of discovery rises principally with the capability of agents tasked with understanding it.

## Acknowledgments

We thank the scientists who reviewed conjectures before release for their feedback. We thank the Aquatic Symbiosis Genomics project, ERGA-BGE, ATLASea (supported by the French National Research Agency under France 2030, ANR-22-EXAT-0001 to 0004), and the Catalan Initiative for the Earth BioGenome Project for genome assemblies. A portion of these data were produced by the US Department of Energy Joint Genome Institute (https://ror.org/04xm1d337; operated under Contract No. DE-AC02-05CH11231) in collaboration with the user community.

## Author contributions

Conceptualization: P.H.Y., J.K., T.P., R.S.M., E.K.-A., M.G.D., N.T.P. Methodology and agent systems: P.H.Y., J.K., T.P., R.S.M., A.L., P.Y., M.G.D. Computational investigation: P.H.Y., J.K., T.P., A.L., J.S.A., J.A.B., E.B.R., E.L.M., M.G.D., N.T.P. Experiments: P.H.Y., C.C., A.C., N.T.P. Curation of conjectures: P.H.Y., J.K., T.P., R.S.M., C.C., A.C., A.L., J.S.A., P.Y., J.A.B., B.R.D., E.B.R., E.L.M., M.L.M., J.H., E.K.-A., M.G.D., N.T.P. Project administration: K.G., A.R. Supervision: E.K.-A., M.G.D., N.T.P. Writing: P.H.Y., J.K., T.P., M.G.D., N.T.P.

## Competing interests

All authors are employees of Anthropic and may hold equity in the company. Anthropic has filed provisional patent applications related to FRIDGE and Ebg. M.G.D. acknowledges outside interest in Stylus Medicine.

## Data, code, and materials availability

The conjectures and their data packages are available through Claude Conjectures (https://conjectures.claude.com). The sequence and structure data behind each conjecture are public, and each data package lists its accession numbers. The source code of VIA-align is being released under the Apache 2.0 license at https://github.com/anthropics/via-align. A public version of mgdb, our metagenomic database, is being released as a connector for Claude at https://conjectures.claude.com/methods/mgdb.

## Materials and Methods

### Research campaigns

Campaigns were run primarily with two internal models, Model 4 from week 1 and Model 7 from week 8, alongside other Claude models. The models worked as agents that wrote and ran code in a sandbox with standard bioinformatics programs, public databases, and a metagenomic protein database^12,65^. Some campaigns were fully autonomous after initiation. In others, scientists posed a question and gave feedback in a shared discussion thread. Agents chose their own analyses, often with access to the results of other campaigns, and recorded each claim as a lead. Leads that scientists selected for release were termed conjectures.

### Genome gazing

A total of 15.4 million windows of up to 64 kb (601 billion distinct bases) were sampled from 533,564 prokaryotic, eukaryotic, and viral genomes and contigs. The windows were read in weeks 3 to 11 by an early version of Mythos 5.2, two other internal models, and, from week 8, Model 7. Each model received the sequence and its open reading frames (ORFs), without tools or the organism name, and ran at extra-high reasoning effort. It was asked to report “anything that seems novel, unusual, interesting or previously undescribed” and to score each observation for interest. Separate agents then checked the highest-ranked observations (1.5% of 280 million) against sequence, structure, and literature databases for up to 4 h each. Of their 4.2 million reports, the 3.8 million not refuted or set aside were counted as leads. These agents classified each lead as known, a new variant, a new member of a family, or categorically new. Merging leads by wording gave 1.23 million groups, and because a model judged 62% of 600 sampled merges to be correct, the number of unique leads was estimated at 2.1 million.

### Re-examination of FLSHclust

Scientists directed agents to search the 127,994 repeat-associated protein clusters of FLSHclust^4^ for systems that the published analysis had not described. The agents reviewed approximately 100,000 clusters, reading up to 10 kb on either side of the gene of interest. Structures were predicted with AlphaFold2 (ref. 2) for 3,196 protein families of unknown function, from which an agent selected FRIDGE.

### Protein structure comparison with VIA-align

VIA-align was written by Claude agents, with scientists setting the goal and supplying a benchmark. The program was run all-by-all on 2.27 million structures, mostly cluster representatives of the AlphaFold Database^3,13^. The 2.6 trillion pairs were first screened for similar local geometry by a neural network trained on pairs of related structures. The 19.5 billion pairs that passed (fewer than 1%) were aligned by optimizing the DALI similarity score^66^. Agents then wrote programs to scan the top 5 billion pairs from the screen and examined the hits.

VIA-align was compared with DaliLite v5 (ref. 67), LoL-align^68^, Foldseek^69^, TM-align^70^, SPfast^71^, 0p (ref. 72), GTalign^73^, and Reseek^74^. Two sets were held out from development, scored once, and rescored with the final program: 665 hard pairs from ECOD^75^ and 494 easier pairs from clans new in Pfam 39.0 (ref. 76). A shared domain was counted as found if the alignment covered half of its core and scored above 99% of unrelated pairs.

The remaining sets were seen during development. The same criterion was applied to 234 SCOPe pairs^77^, as isolated domains and as whole chains. On SCOPe40, the share of relatives ranked above the first false hit was measured for 639 queries with family, superfamily, and fold partners, using the published results of DALI, TM-align, and Foldseek^69^. On whole chains of SCOPe40 (3,408 queries), VIA-align was also run as an all-by-all search whose score draws on other chains in the set. None of these chains was used to train the search, but the set was used in tuning. Alignments were scored for core helices and strands on 1,812 pairs of AlphaFold models from 14 Pfam families in five superfamilies and for active-site residues on 211 pairs of solved chains from different families. The time to align one query with all structures was estimated from 20 queries on part of the database.

### Lead ranking and conjecture selection

Agents flagged promising leads for review and scored them for impact and evidence. Agents also posted leads to a forum. The numbers of new leads posted and of those that people engaged with (by a reply, link, or reaction) were estimated from a sample.

To select conjectures, approximately 690 highly ranked leads were reviewed by 17 scientists. Agents checked these against the literature and available data, and the claims were narrowed to match the strength of the evidence. The leads were then ranked by impact, odds of being true, novelty, and quality, using scores from Claude and scientists. The top of this list was manually curated to produce the final conjecture list.

### Rubric rating of leads

The significance of leads was rated on a five-point rubric, from a minor detail (1) to broad impact across biology (5), and leads rated 4 or 5 were defined as top-rated. Each lead was rated two or three times by Model 7 (medium reasoning effort), blind to the model that had recorded it and guided by approximately 50 example leads assessed by scientists. The broadest claim supported by the lead’s observations was assumed to be true and scored for significance to biology and usefulness as a tool, and the higher score was kept.

### Time course of leads and conjectures

Flagged leads and genome gazing leads with a recorded date were counted cumulatively. Claude classified the conjectures by data source and dated 267 by their first recorded mention. Claude also read the records of 231 of the 270 conjectures to judge whether each main claim rests on another team’s result. Leads and conjectures from all models were assigned by date to the Model 4 and Model 7 periods, which also differed in data, prompts, and number of agents.

To compare the periods, Model 7 rated a stratified sample of 15,368 of the 112,943 flagged leads dated through week 10, and counts were weighted to represent the full set. The 1,201 sampled leads rated 3 or higher were regraded without the examples, on the claim as written, with the rubric alone, or with both of the latter changes. Weekly yield was calculated as top-rated leads per billion output tokens of all models. Only agent sessions with dated token counts were used; these produced 57% of top-rated leads and did not include genome gazing.

### Exon prediction benchmark

A total of 236 windows of 32 kb were selected at expressed, spliced genes in 35 eukaryotic genomes released in GenBank after every model’s training cutoff. Five Claude models (Opus 5, Opus 5.5, Mythos 5.2, Model 4, and Model 7) read each window at medium reasoning effort, without tools or the organism name, and were asked to locate all coding exons. The same windows were annotated with AUGUSTUS^78^ (species parameters chosen per genome), with a gene finder trained on Evo 2 embeddings^79^ of 84 other genomes, and with Helixer^80^ and miniprot^81^. Predictions were scored for exact matches to the 2,131 coding exon junctions observed in RNA-seq reads. The percentage found was averaged over species, and replies cut at the output limit (160,000 tokens) were returned to the model in full with a request for a final answer. Precision was the share of calls that the reads confirmed among those that they could judge, and output tokens included reasoning.

To test prokaryotic annotation, the models, at medium effort, read 187 windows of up to 64 kb, with their ORFs, from 95 bacterial and archaeal genomes released after every model’s training cutoff (95 random and 92 containing an RNA feature other than a tRNA, or a CRISPR array). The share of features in the NCBI annotation that each model found was scored. No reply reached the output limit, and six refused replies counted as misses.

### Genetic system classification benchmark

A total of 101 loci that encode genetic systems were collected from 76 recent bioRxiv preprints. The same five models read each locus twice, as described for genome gazing. The Opus and Mythos models were rerun without the biological safety filter and with a final answer requested when a reply reached the output limit (up to 160,000 tokens). Opus 5.5 wrote an answer key from each preprint. Two blinded judges, Opus 5.5 and Mythos 5.2, used the key to score whether each reply named the correct type of system (and a third vote by Opus 5.5 settled disagreements). After the scores were seen, 45 more loci were collected and scored in the same way. Scores are reported separately for 47 loci published after the models’ training cutoffs and 46 published before, with the exception of Model 4, which omitted two in each set. Models 4 and 7 ran with all filters on and without a requested final answer. Scores were compared with those of the specialist tools PADLOC, Infernal with Rfam, ISEScan, IntegronFinder, MinCED, and CRISPRCasTyper, pooled as one system. Seven other post-cutoff loci were left out because the finding, or related work by the authors, was already public.

### Tool-building benchmark

Mythos 5.2, Model 4, and Model 7 were asked to write a protein structure search program from scratch. Three teams of 10 agents per model worked offline for 6 h with five papers, 3,895 practice structures, and the scoring code. Their programs were compared on the largest of four held-out sets (5,450 structures) at the shortest of three time limits (15.5 s). Search sensitivity, the mean of six scores for finding and aligning true relatives, was plotted against CPU time.

### Ebg expression and purification

EbgA with an N-terminal His tag was expressed from pET-21(+), alone or with untagged EbgC, in *E. coli* T7 Express. Cultures (50 mL) were grown in Terrific Broth at 37 °C, induced with 1 mM IPTG for 4 h, and lysed in B-PER. Proteins were purified by affinity (HisTrap) and size-exclusion (Superose 6) chromatography, the latter in 50 mM HEPES pH 7.5, 300 mM NaCl, 2 mM MgCl₂, and 0.5 mM TCEP. The catalytic mutant (EbgA E512Q with EbgC) was purified in the same way.

### Gal-Hyl hydrolysis and thin-layer chromatography

Each enzyme (0.67 µM monomer) was incubated with 10 mM Gal-Hyl (MedChemExpress HY-113230B) at 37 °C in 37.5 mM HEPES pH 7.5, 146 mM KCl, 2.9 mM MgSO₄, and 50 mM NaCl. Reactions with EbgA, alone or with EbgC, were sampled at 5 min, 2 h, and 18 h. Catalytic mutant, LacZ (Sigma G5635), and no-enzyme controls were sampled at 18 h. After quenching at 80 °C for 5 min, 1 µL of each sample was spotted on silica plates, which were developed in 1-butanol, acetic acid, and water (2:1:1). Products were stained with orcinol or ninhydrin and identified by co-migration with galactose and hydroxylysine standards. Contrast and saturation were raised evenly across each plate image.

### FRIDGE target-site prediction

Agents working with scientists inferred a targeting rule from covariation between the two variable five-base segments of each repeat, aided by two related structures. Sites were predicted by treating these segments as overlapping guides that pair with opposite DNA strands. To measure site depletion, guides were annotated in 43 complete FRIDGE-encoding genomes, without blinding to the outcome. Each genome was searched for its own predicted sites, and counts were compared with those expected under a fifth-order Markov model. Reversed sites and sites with one mismatch served as controls.

### FRIDGE cleavage assay

Each of 26 FRIDGE orthologs was expressed with one repeat of its array in the PURExpress cell-free system (New England Biolabs) at 37 °C for 4 h. Reactions were incubated for 2 h at 30 °C in 20 mM HEPES pH 7, 10 mM MgCl₂, and 1 mM DTT with about 20 nM of a 60-bp DNA duplex that contained the predicted target site and carried 5′ 6-FAM on the top strand and 5′ Cy5 on the bottom strand. Products were resolved on urea gels, and agents quantified the bands.

Two orthologs could not be assayed. The other 24 were scored for cleavage of more than 10% of each strand, a threshold set after a pilot experiment. The four active orthologs were retested in duplicate on their targets and on an unrelated, non-target duplex, beside Asp-to-Ala mutants of the RuvC active site. Lanes were assigned by band pattern.

### Identification of coral nucleases

Agents identified coral relatives of Eco29kI from Pfam^76^ annotations (PF09517) and then searched the genomes of 98 stony coral species. The resulting proteins were examined for the six catalytic and three motif-reading residues of Eco29kI. Coral assemblies were searched for a partner methylase, and hits were inspected manually. To test for contamination, the genes flanking the nuclease were compared between species, and its introns were checked against 11 *Stylophora* RNA-seq libraries. Predicted nuclease structures were later aligned to Eco29kI (PDB 3MX1) with VIA-align.

### Coral nuclease assay

Twelve coral proteins, including W04 (*Pocillopora capitata*), W08 (*Echinopora horrida*), and W09 (*Astreopora myriophthalma*), were expressed in PURExpress at 37 °C for 4 h. Catalytic mutants (W04 E134A, W08 E296A, and W09 E179A) and no-template reactions served as controls. Without protein purification or quantification, reactions were incubated with phage lambda (27 ng/µL) and ΦX174 DNA (10 ng/µL) in 20 mM HEPES pH 7.0, 10 mM MgCl₂, and 1 mM DTT at 16 °C for 16 h. Products were resolved on agarose gels and scored for loss of intact DNA. To look for discrete bands, the three active proteins were expressed again, serially diluted, and assayed on unmethylated lambda DNA at 30 °C for 2 h, with mutant, heated, and EDTA controls.

### Identification of animal inteins

Agents scanned 1,254 animal genomes for intein domains, traced hits to the DNA polymerases of Polintons, and extended the search to further genomes and unassembled reads. Predicted structures of ten of these polymerases were later aligned to the archaeal intein PI-TkoII (PDB 2CW7) with VIA-align. Intact inteins (1,659 of 4,802) were checked for both catalytic aspartates of the LAGLIDADG homing endonuclease. To test for intein movement, Polinton copies within a genome were compared at synonymous sites. Movement was inferred if their inteins were less than half as divergent as their polymerases.

### Intein splicing assay

Five Polinton inteins were taken from genome assemblies (GCA_964187785.1, GCA_964266695.1, GCA_965120465.1, GCA_977019725.1, and GCA_051362365.1). Each was inserted between SNAP-tag and GFP, with a TEV protease site before GFP. Controls were the C-terminal Asn-to-Ala mutant of each intein, a known archaeal intein (Mvu-M7 Pol-3), and an intein-free size marker.

In the reported experiment, synthetic templates were expressed in PURExpress at 30 °C for approximately 5 h. SNAP-Surface 649 (5 µM) was added after approximately 3 h. Reactions were diluted 3:7 to 100 mM Tris-HCl pH 8.0, 0.05% Triton X-100, and 1 mM DTT, held at 30 °C for 2 h and at 4 °C overnight, and stored frozen. Proteins were separated on 8 to 16% Tris-glycine SDS-PAGE gels without heating and imaged for SNAP-Surface 649 and GFP fluorescence (ChemiDoc MP). Brightness of the Solen lanes was raised linearly, apart from the other lanes of the gel and equally for wild type and mutant.

### Controlled campaigns

In 24-h runs without human input, Opus 5, Mythos 5.1, Opus 5.5, Mythos 5.2, Model 4, and Model 7 were compared. Each run used one of three datasets: 1) 199,214 prokaryotic genomes plus viral and eukaryotic genomes, 2) the FLSHclust clusters, or 3) structural matches from VIA-align and an earlier program. For every model and dataset, ten single agents and three teams each of 10, 30, and 100 agents were run.

Agents were given the significance scale and asked to find anything novel or unusual, rule out artifacts, and check the literature. They worked offline with standard bioinformatics programs, structure predictions, and 4.9 million PubMed Central articles. All models ran at maximum reasoning effort. Each team had a coordinating agent and shared messages, leads, and code. Teams also created other roles, such as tool builders, peer reviewers, red teams, and auditors, which a model labeled from the logs of 100 teams.

All grading was performed by Model 7. Each lead was rewritten in neutral words, and duplicates were merged across runs. Two blinded graders then checked all leads rated 4 or higher and a sample of the rest, and upheld leads were rated for significance as described above.

To test for grader bias, samples of the leads were regraded by other Claude models, and the ratings and the advantage of Model 7 over Mythos 5.2 were compared across graders.

Each lead was weighted by its uncalibrated probability of being true. Cumulative counts were averaged over replicate runs for each dataset, and summed over datasets. Top-rated leads of longer runs were plotted against time and output tokens to test for the delayed scaling reported for agent teams^82^. For each top-rated lead, the other runs on the same dataset that also found it were counted. For teams of 30, the yield per token was fitted as an exponential function of the capability index, AECI^14,15^. To estimate the time that smaller teams need to match 100 agents, longer runs of Model 7 (54 to 124 h) were extrapolated at three growth rates, shown as a range with its midpoint.

### Rederivation test

Tests were built for the 270 curated conjectures^12^. Each test contained the underlying loci, usually with predicted structures, sequencing reads, or expression data. Organism names, accessions, and functional annotations other than Pfam hits were removed. Seven models, including Opus 4.6, were asked to report the features and likely function of the loci. They worked offline at maximum reasoning effort with Pfam, Swiss-Prot, and programs including HMMER, BLAST+, and Foldseek. Each model made 20 attempts per test, with up to 15 h and 1 million output tokens per attempt. As a control, the prompt was given without data or tools. A subset of tests was also run with less evidence: two sequences or two loci without tools, or all loci with sequence tools only. In a separate recall test, Model 7 and Mythos 5.2 were asked what they knew about each named organism, gene family, or feature; no answer showed recall of the lead being tested, although Ebg and FRIDGE predated the training cutoff of Model 7.

Claude Mythos 5 scored each report against a rubric of 5 to 10 claims. As a test of specificity, look-alike tests were built for 12 leads from well-characterized systems, most of them named in databases, and a blind judge rated whether the main claim of each report was new, significant, and confidently stated.

### Metaproteomic search for homocysteate

Solirubrobacterales genomes were defined as carriers if they encoded a long GAA-reading tRNA, an additional aminoacyl-tRNA synthetase, and a homocysteine synthase-like enzyme. GAA usage at catalytic and invariant glutamates was compared between 63 carriers and 70 relatives. To examine the residue at GAA, agents reanalyzed published mass spectra from farm, mire, bog, and forest soils^38–41^ (PXD011737 to PXD011739, PXD011891, PXD009096, PXD019912, and PXD063748). Spectra were searched with programs written by the agents (trypsin; precursor tolerance, 6 to 14 ppm, whole isolation window for farm soil; fragment tolerance, 8 to 20 ppm) against proteins from the same soils or from 746 genomes of the Genome Taxonomy Database with carrier-like codon usage. The homocysteate mass, first seen in an exploratory search, was specified as a modification of glutamate (+35.967 Da). Most searches allowed it only at GAA and included control masses and decoys; unmodified peptides were filtered at a 1% false discovery rate in most searches (5% for farm soils). The codons of each peptide were then read from soil DNA, and unmodified peptides were kept only if assigned to carriers. Matches were inspected manually, and dozens that were discordant with the codon and one contrary test were excluded. The remaining sites were counted by codon.

In a post hoc analysis, peptides from 16 of the 30 forest soil runs were sequenced *de novo* with an in-house program and matched to DNA reads. Agents selected 66 gene families in which a peptide carried the homocysteate mass and scored their GAA and GAG positions for this mass.

### Mapping of mitochondrial guide RNAs

Sequences of the *cox1*, *cob*, *nad1*, *nad4*, *nad5*, and *nad7* mRNAs were taken from public RNA data of the flagellate 10D (CCAP 1982/1)^46^. Their genes were sought in five seawater metagenomes (940 million reads) that contained the 10D mitochondrial rRNA gene. Reads were searched for 24-nt segments of each mRNA and, to detect cryptogenes, for 16-nt segments with uridines removed; expected counts were scaled from the depth of the rRNA gene or from gene depth in a relative.

Minicircle-like units with one short match to an mRNA were annotated as guide genes, and their transcripts were identified in the RNA data. To reconstruct *cox1*, guides pooled from three studies were joined by their overlaps. After inspection, 43 mRNA fragments inconsistent with assembly from guides were excluded. To find partly assembled mRNAs, 18 RNA-seq runs of a sister lineage were searched for junctions between the common 5′ leader and an internal mRNA position. Such junctions were equally frequent in control mRNAs with neither guides nor detectable genes. The number of junctions at the first base of a guide was compared with that expected by chance.

### Splicing analysis of ciliate exon arrays

Arrays of 1- and 2-nt exons were identified in long reads of *Campanella sinica*, *Epistylis hentscheli*, and *Vorticella campanula*^51^. To measure splicing, 94 arrays with RNA reads across every splice junction were selected. Reads were kept if they matched an array exactly (approximately 10% of reads) and spanned at least three introns. These 1,338 RNA reads were weighted to correct for subsampling and scored for the share of introns removed.

To test for protein coding, TGA stop codons were counted in each frame of the longest array per sequence group and compared with the number expected from the frequencies of 1- and 2-nt exons in each array. To count genes, arrays of ten or more exons were mapped to long-read assemblies, and spliced mRNAs supported by RNA reads (at least 90% of 25-mers) were checked for a complete ORF.

### Shark receptor annotation and expression

Shark, ray, and chimaera genomes were searched with a sequence profile of the GPR139-like family. Genes of the four known olfactory receptor families (OR, TAAR, V1R, and V2R) were identified by profile search and counted if they encoded all seven transmembrane helices without interruption. Expression was measured in public RNA-seq data from five samples with olfactory tissue (three species), all already known to express the family, and from two Greenland shark noses. Transcripts of this family and the four known olfactory receptor families^53^ were counted to calculate the GPR139-like share. Including two nose-enriched MS4A-like genes lowered this share below half in three of six species. Other shark organs and the noses of seven other vertebrates were counted for comparison.

### Association analysis of *Wolbachia* repeat genes

C-to-T changes were counted among the rRNA gene copies of insect genome assemblies, and 408 of 448 genomes could be classified as having (at least 10% of copies at any of seven positions) or lacking (none at all seven) the changes. To find associated genes, agents translated the genomes in six frames and split all ORFs of at least 120 codons into seven-residue k-mers. From a random half, k-mers that passed frequency filters (including 2.5-fold enrichment in changed genomes) were tested for association with the changes by a Cochran-Mantel-Haenszel test stratified by genus, with Bonferroni correction for all 415 million.

The top-ranked k-mers all came from one family of *Wolbachia* repeat genes, with the top k-mer lying in the repeats. This family occurs in four forms, of which the one with six terminal repeats was analyzed further. Changes were counted in 864 moth and butterfly species with or without this form.

### Inference of the *Wolbachia* repeat code

The tandem amino acid repeats were aligned to the DNA beside the C-to-T sites, with the hypervariable residue of each repeat facing one base. The best-fitting alignments were chosen using all sites, including those later held out. A residue-to-base code was fitted on half of the aligned regions. Its accuracy on the other half was compared with the baseline of always predicting the most common base. For reference, the TAL effector code was scored on held-out natural targets of 14 effectors^59^.

### Detection of ring swarms

DNA rings were identified in short-read assemblies of molds as small, A+T-rich contigs with matching ends. They were searched for capsid genes and 19 core genes of giant viruses, and hits were pooled across strains. Size, gene number, and gene length were measured in 23 libraries with at least 20 rings. Polymerase genes were also sought in all contigs and reads of 59 positive strains. In seven long-read libraries, molecules that joined ring sequence to chromosomes or to other rings were compared with the numbers expected if rings were integrated or arrayed.

To determine prevalence, public sequencing libraries from 1,101 Mucorales strains were surveyed without blinding. A strain was scored as positive if it had at least 20 rings and, where annotated, four core gene families. Three positive libraries deposited under related genera were reassigned to Mucorales by the sequence of a host gene. A further 27 held-out strains were screened, none of which was positive. To assess inheritance, 316 rings of one *Rhizopus microsporus* clone were sought in sequencing data from its published spore lineage^60^.

## Supplementary Information

**Supplementary Figure 1.**
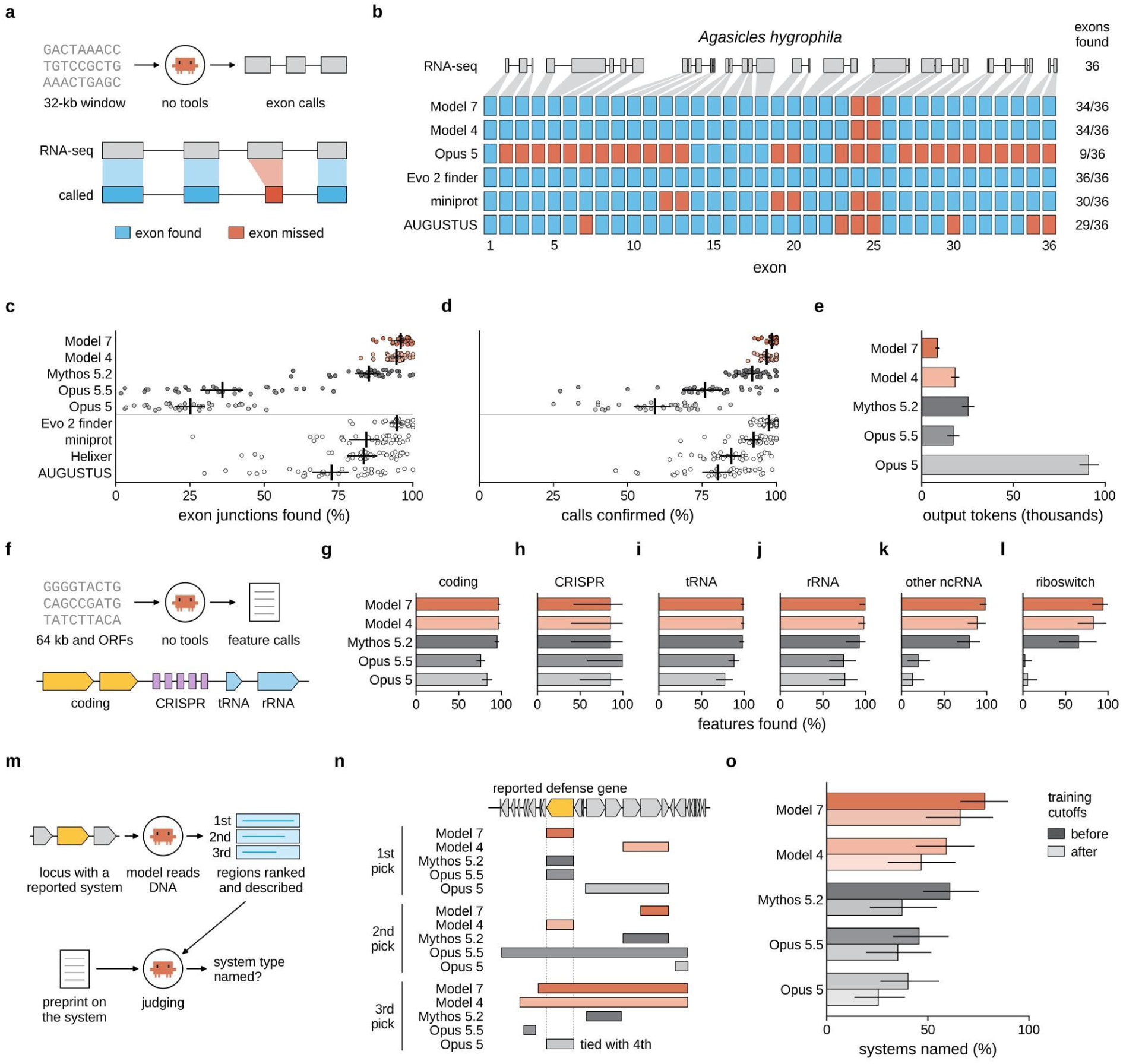
Benchmarks of genome vision capability. **(a)** Schematic of the exon benchmark. **(b)** Exons found or missed by each method in an example window of *Agasicles hygrophila*. Found, all splice sites matched. **(c-e)** Exon junctions found **(c)**, calls confirmed by RNA-seq reads **(d)**, and output tokens per window **(e)**. Points, species; thick lines and bars, means. **(f)** Schematic of the annotation benchmark. **(g-l)** Annotated features found in bacterial and archaeal genomes, by feature type. Other ncRNA, RNase P, tmRNA, SRP, and 6S RNA. **(m)** Schematic of the genetic system classification benchmark. **(n)** Top three regions picked by each model at a hand-picked locus of *Pantoea agglomerans*. Gold, reported antiphage defense gene. **(o)** Loci with the system correctly named, for preprints posted before or after the training cutoffs. Thin lines, 95% intervals.

**Supplementary Figure 2.**
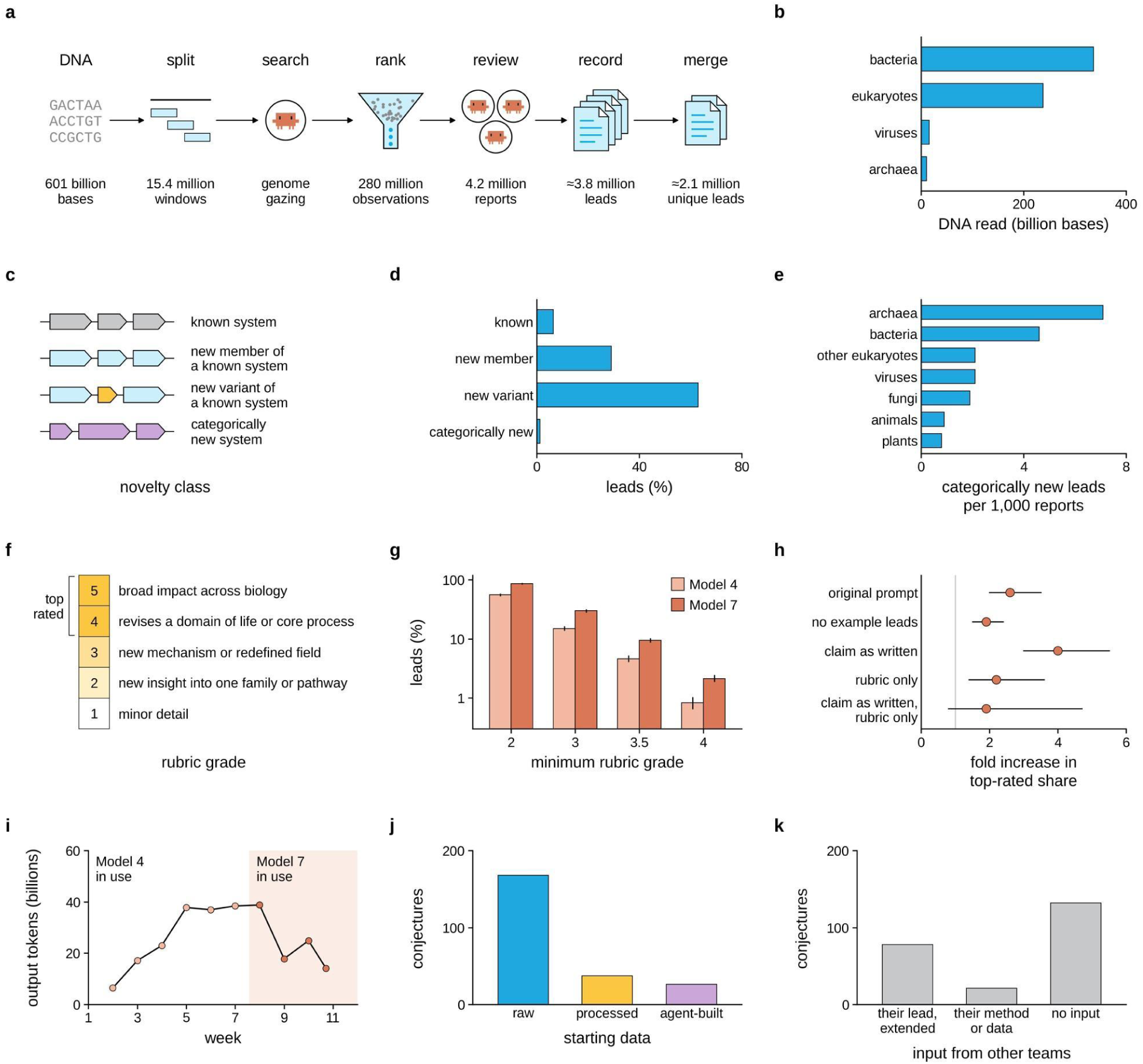
Leads, ratings, and origin of conjectures. **(a)** Schematic of genome gazing. **(b)** DNA read, by group. **(c)** Schematic of the novelty classes assigned by reviewing agents. **(d)** Leads by novelty class. **(e)** Categorically new leads per 1,000 reports, by group, through week 9. **(f)** Five-point rubric, as in Fig. 2b. **(g)** Flagged leads at or above each grade while Model 4 or Model 7 was in use (all models). **(h)** Fold increase in the top-rated share between these periods under different grading prompts. Gray line, no change. **(i)** Output tokens per week for Fig. 2e. **(j-k)** Conjectures by starting data **(j)** and by input from other teams **(k)**. Lines, 95% intervals.

**Supplementary Figure 3.**
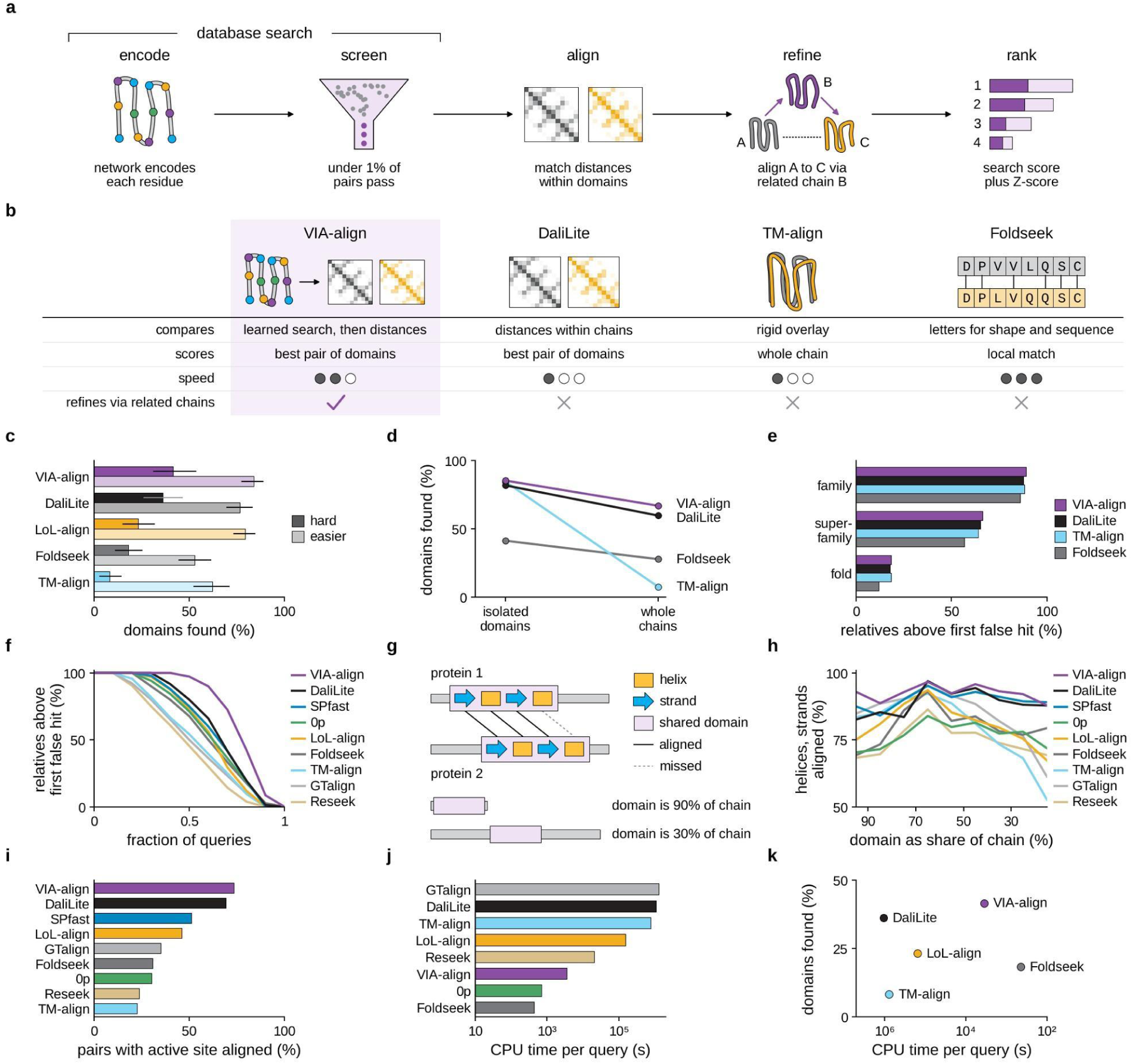
Design and benchmarks of VIA-align. **(a)** Schematic of VIA-align, which uses the scoring formula of DALI^66^ but does not run DaliLite. **(b)** Comparison of structure alignment programs. **(c-d)** Shared domains found in two held-out sets **(c)** and in SCOPe pairs as isolated domains or whole chains **(d)**. Lines, 95% intervals. **(e-f)** Relatives ranked above the first false hit in SCOPe40 domains **(e)** and whole chains **(f)**. Only **(f)** ran VIA-align as a search that uses related chains. **(g)** Schematic of the test in **(h)**. **(h-i)** Core helices and strands **(h)** and active-site residues **(i)** aligned between remote homologs. **( j)** Estimated time to align one query with all structures. **(k)** Shared domains found in hard pairs against the time in **( j)**, which decreases to the right.

**Supplementary Figure 4.**
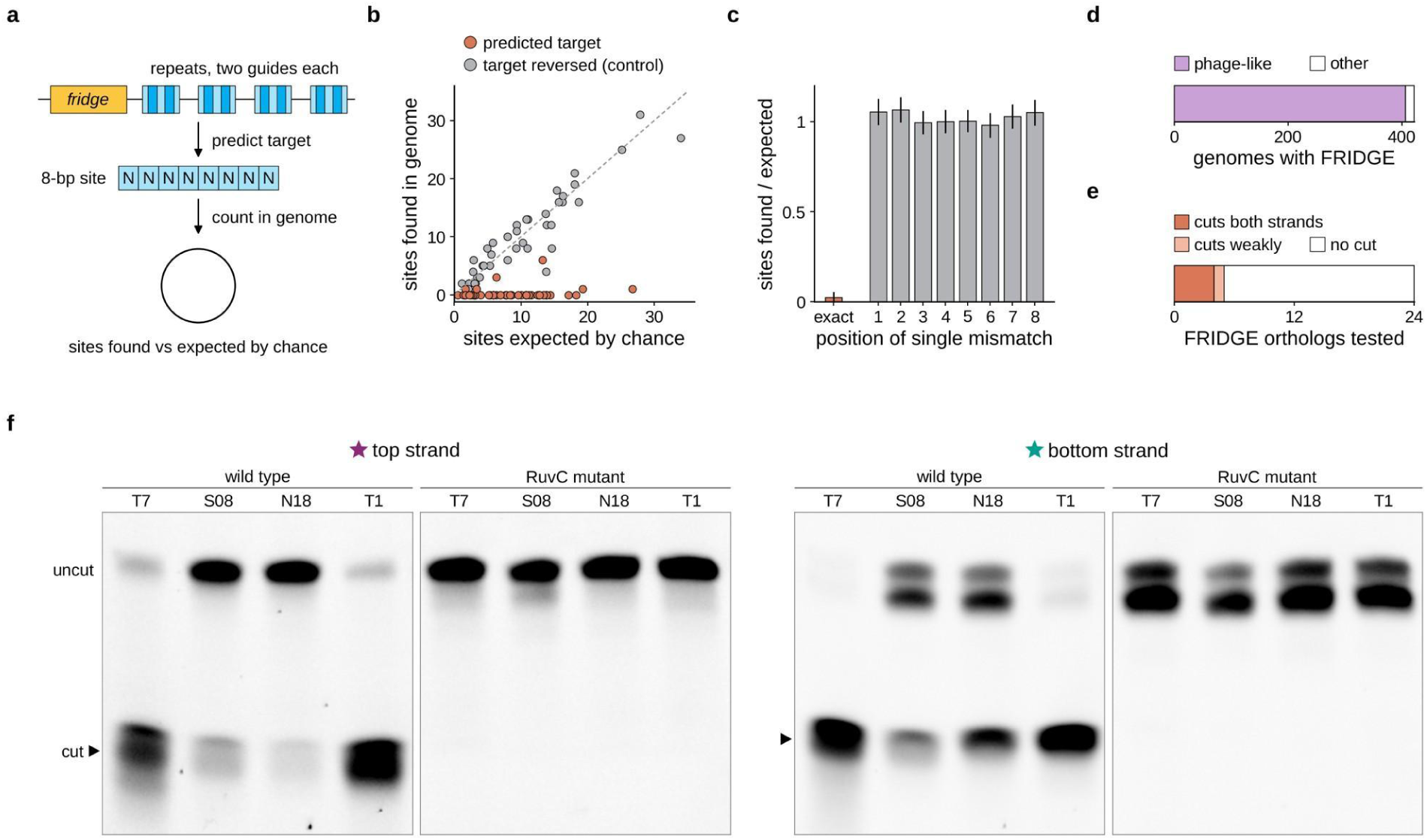
Target prediction and controls for FRIDGE. **(a)** Schematic of the test for target site depletion. **(b)** Predicted and reversed sites found and expected in FRIDGE-encoding genomes. One point is off scale. **(c)** Depletion of exact sites and sites with one mismatch. Lines, 95% intervals. **(d)** FRIDGE-encoding genomes by type. **(e)** Outcome of the cell-free cleavage screen. **(f)** Cleavage by wild-type FRIDGE orthologs and RuvC mutants. Wild-type lanes are repeated from Fig. 3e.

**Supplementary Figure 5.**
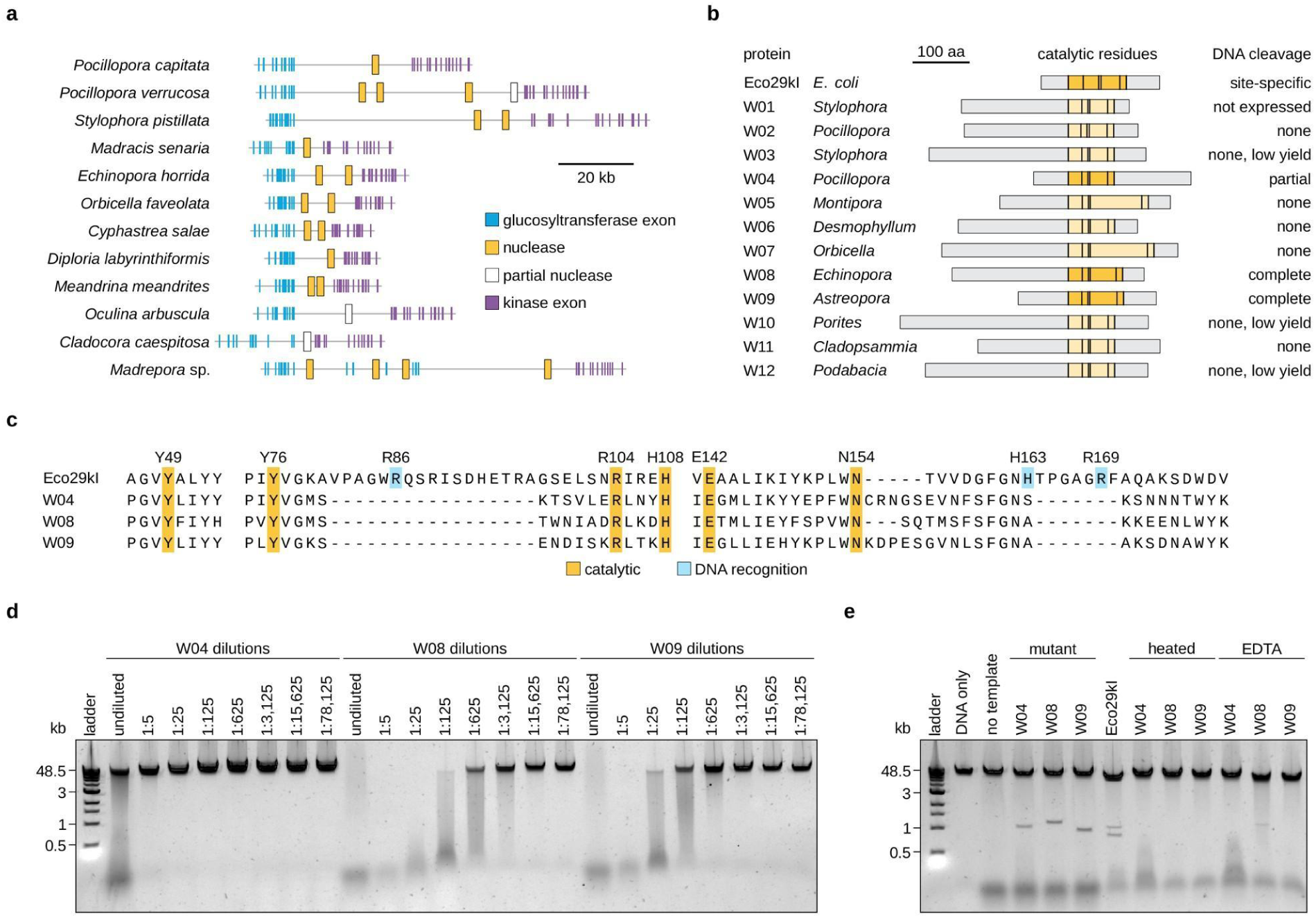
Coral nucleases. **(a)** Nuclease loci in coral genomes, to scale, with nuclease domains widened. White, partial or altered copies. **(b)** Eco29kI and the tested coral proteins, aligned at the first catalytic residue. Ticks, catalytic residues; gold, active proteins. **(c)** Alignment of Eco29kI and the three active proteins at the catalytic residues. **(d-e)** Lambda DNA after incubation with serially diluted proteins **(d)** and controls **(e)**. Bands near 1 kb, gene templates and an Eco29kI fragment.

**Supplementary Figure 6.**
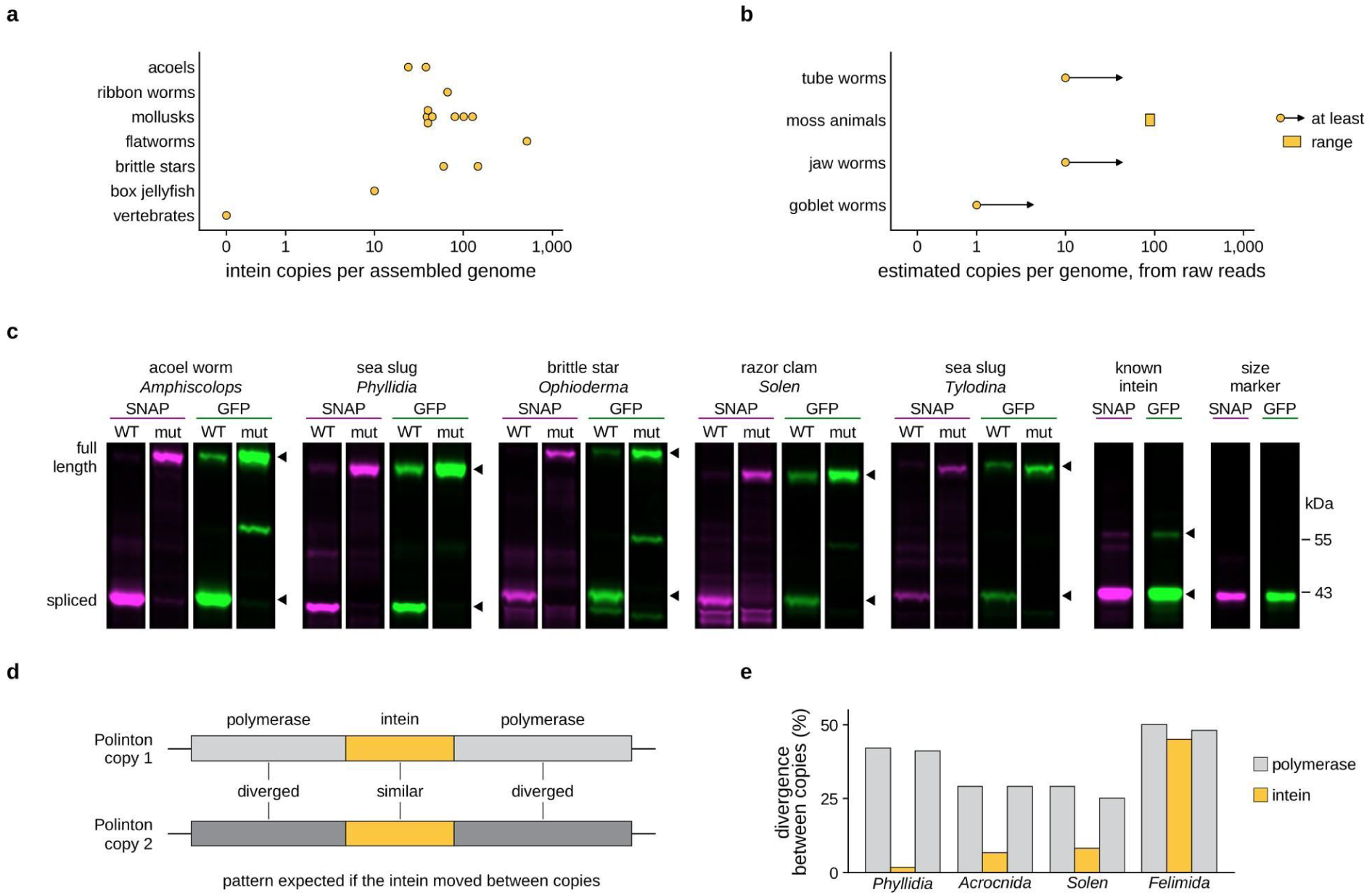
Animal inteins. **(a)** Intein copies in assembled genomes. Points, genomes; vertebrates, pooled. **(b)** Estimated copies in groups seen only in unassembled reads. **(c)** SDS-PAGE as in Fig. 3k, for all five inteins, a known archaeal intein, and an intein-free size marker. The first four inteins are repeated from Fig. 3k. Arrowheads, full-length and spliced proteins; white lines, reordered lanes. **(d)** Schematic of the test for intein movement. **(e)** Divergence of inteins and flanking polymerases between Polinton copies.

**Supplementary Figure 7.**
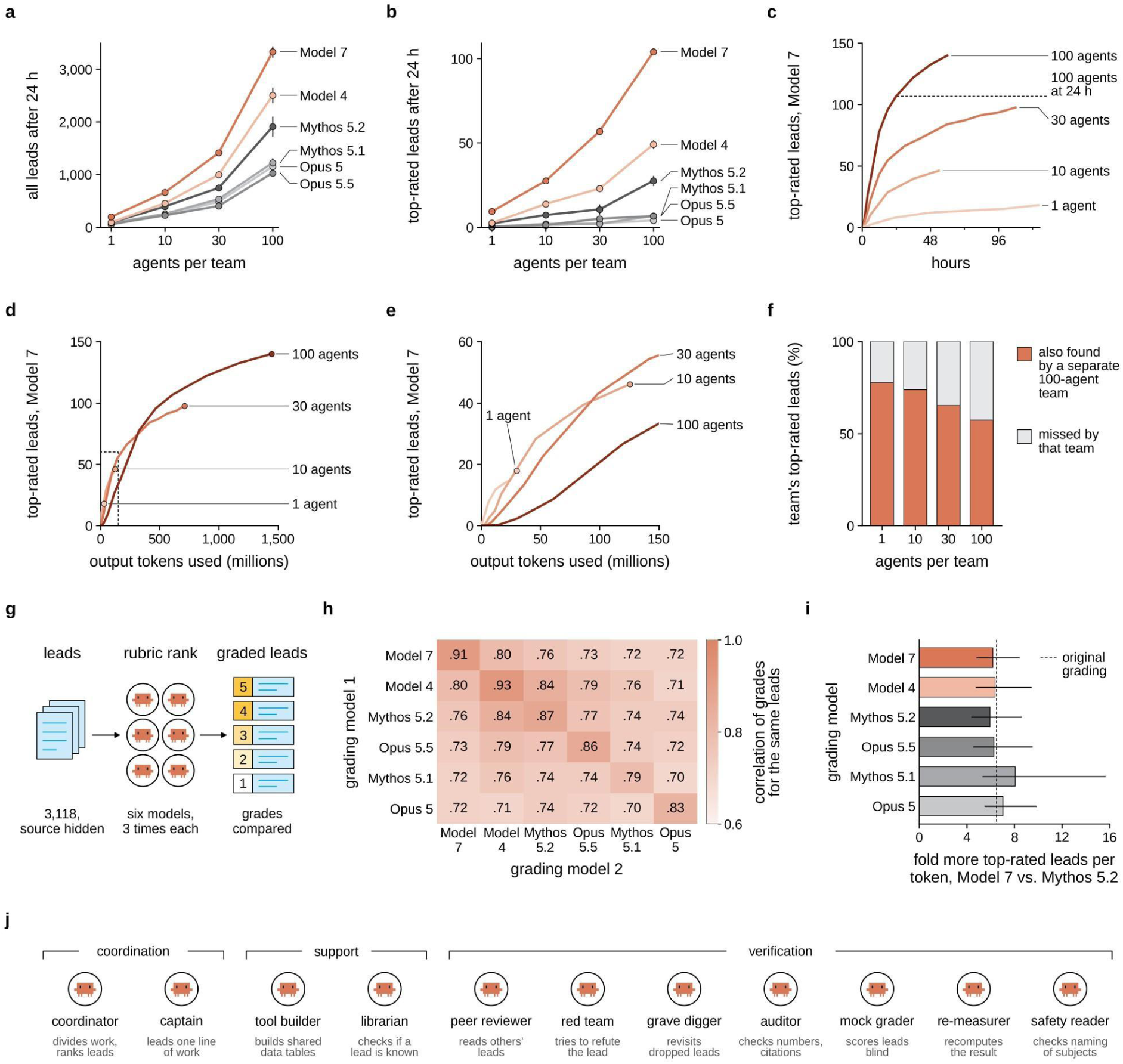
Controlled campaigns by team size and grader. **(a-b)** All leads **(a)** and top-rated leads **(b)** after 24 hours. Lines, standard errors. **(c-e)** Top-rated leads in longer runs of Model 7 by time **(c)** and by output tokens **(d-e)**. Dashed box, region enlarged in **(e)**; points, end of run. **(f)** Top-rated leads also found by a separate team of 100 agents. **(g)** Schematic of the regrading test. **(h)** Spearman correlation between grades of the same leads. Diagonal, two grades by one model. **(i)** Top-rated leads per token of Model 7 relative to Mythos 5.2, pooled over team sizes, by grading model. Dashed line, grades used in Fig. 4; lines, 95% intervals. **(j)** Roles seen in the logs of agent teams.

**Supplementary Figure 8.**
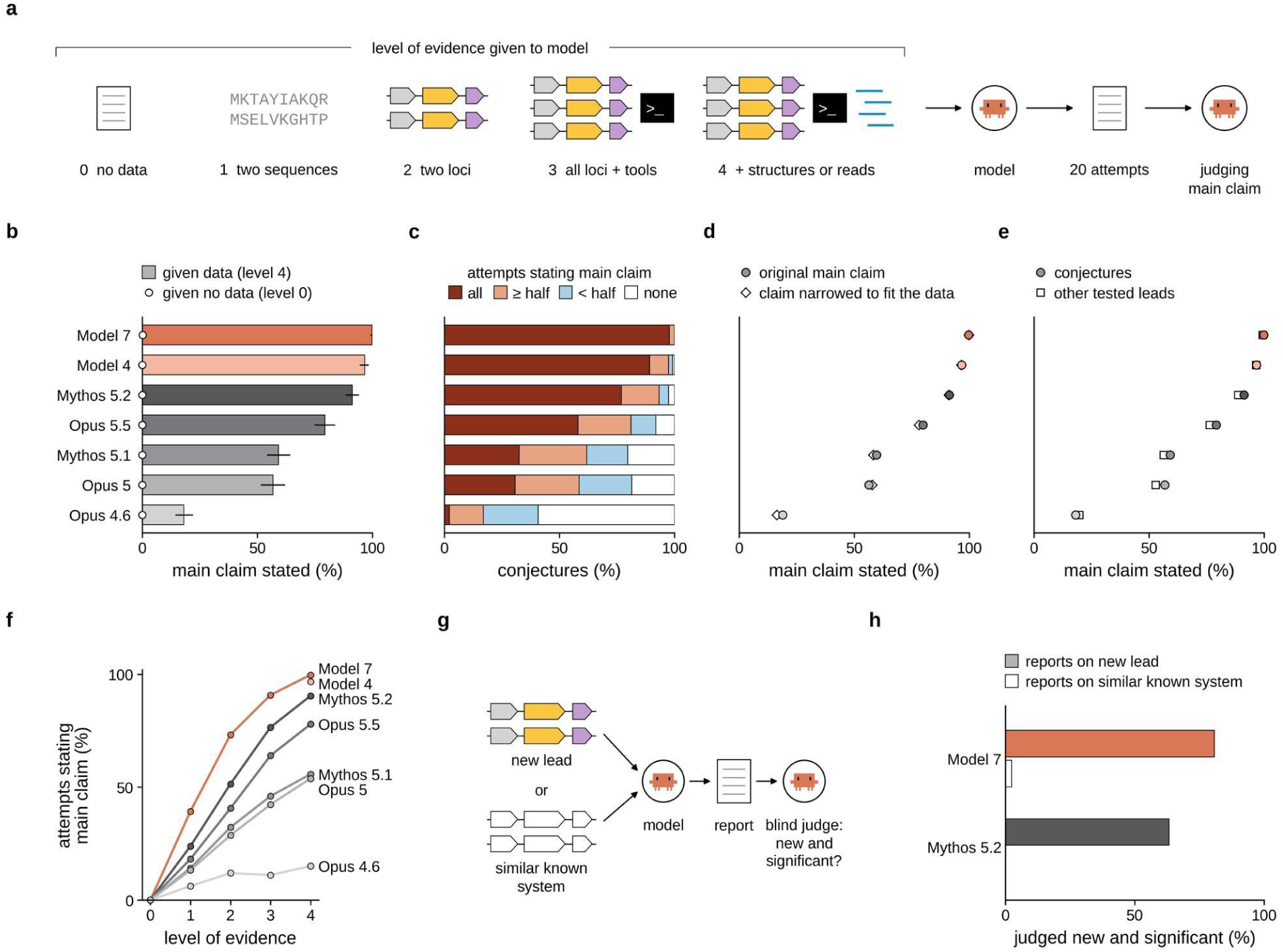
Rederivation test in detail. **(a)** Schematic of the levels of evidence. Level 4 was used in Fig. 4j and **(b-e)**. **(b)** Attempts that stated the main claim, with and without data. Lines, 95% intervals. **(c)** Conjectures by the share of attempts that stated the main claim. **(d-e)** As in **(b)**, for original and narrowed main claims **(d)** and for conjectures and other tested leads **(e)**. **(f)** As in **(b)**, by level of evidence. **(g)** Schematic of the specificity control. **(h)** Reports judged new and significant, for new leads and similar known systems.

**Supplementary Figure 9.**
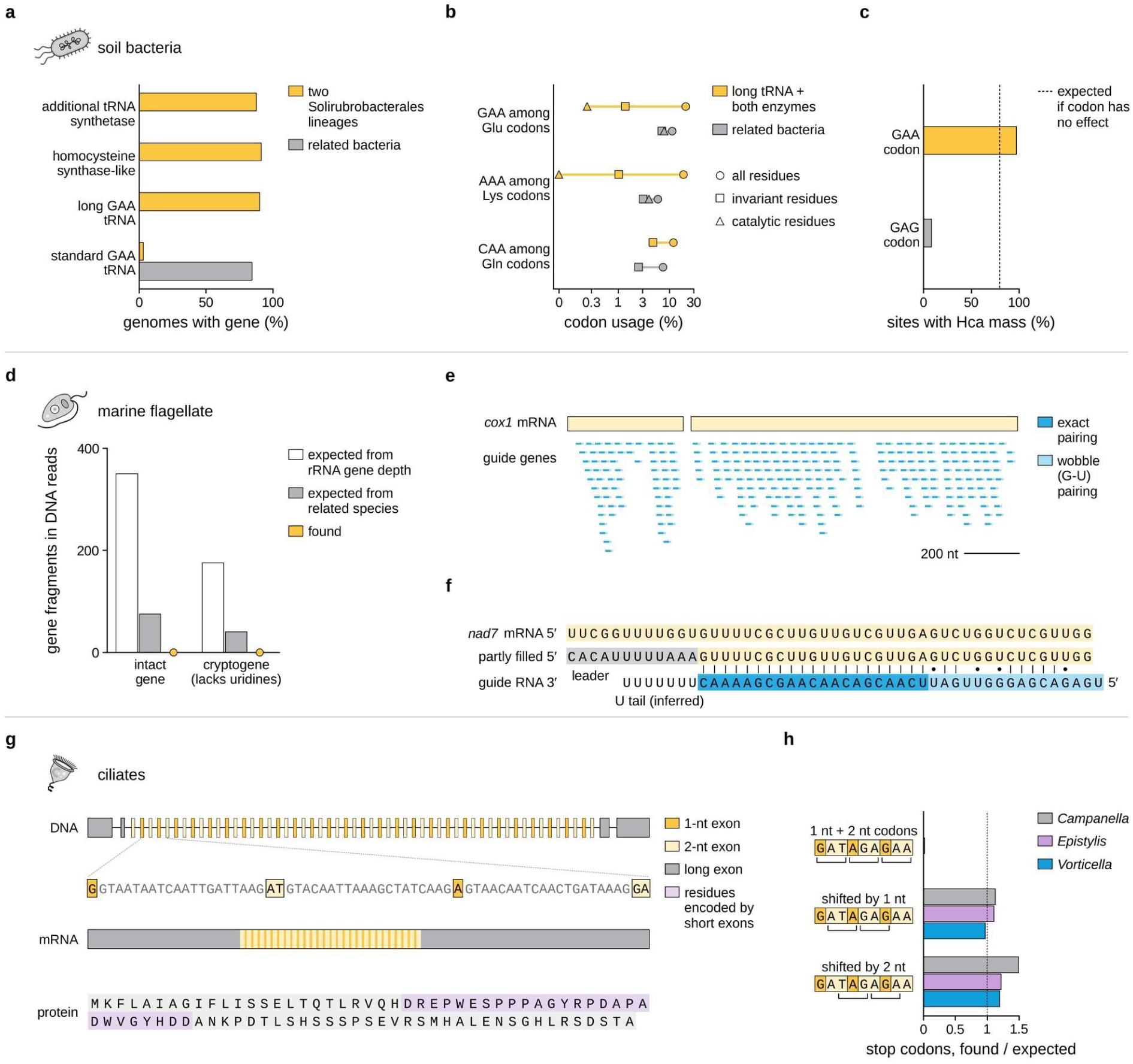
Further evidence for a 23rd amino acid, guide-built mRNAs, and exons shorter than a codon. **(a)** Genomes with each gene in two lineages of soil Solirubrobacterales and in related bacteria. **(b)** Usage of A-ending Glu, Lys, and Gln codons in carriers and relatives. **(c)** GAA and GAG sites with the mass of homocysteate (Hca) in selected gene families of a forest soil. **(d)** Gene fragments expected and found for six mRNAs in seawater metagenomes. **(e)** Guide genes tiled along the *cox1* mRNA. **(f)** RNA read in which the leader joins the *nad7* mRNA at the first base of a guide. Dots, G-U pairs. **(g)** Example exon array gene of *Epistylis hentscheli*, with short exons widened. **(h)** TGA stop codons in each reading frame of the spliced arrays. Dotted line, expected count.

**Supplementary Figure 10.**
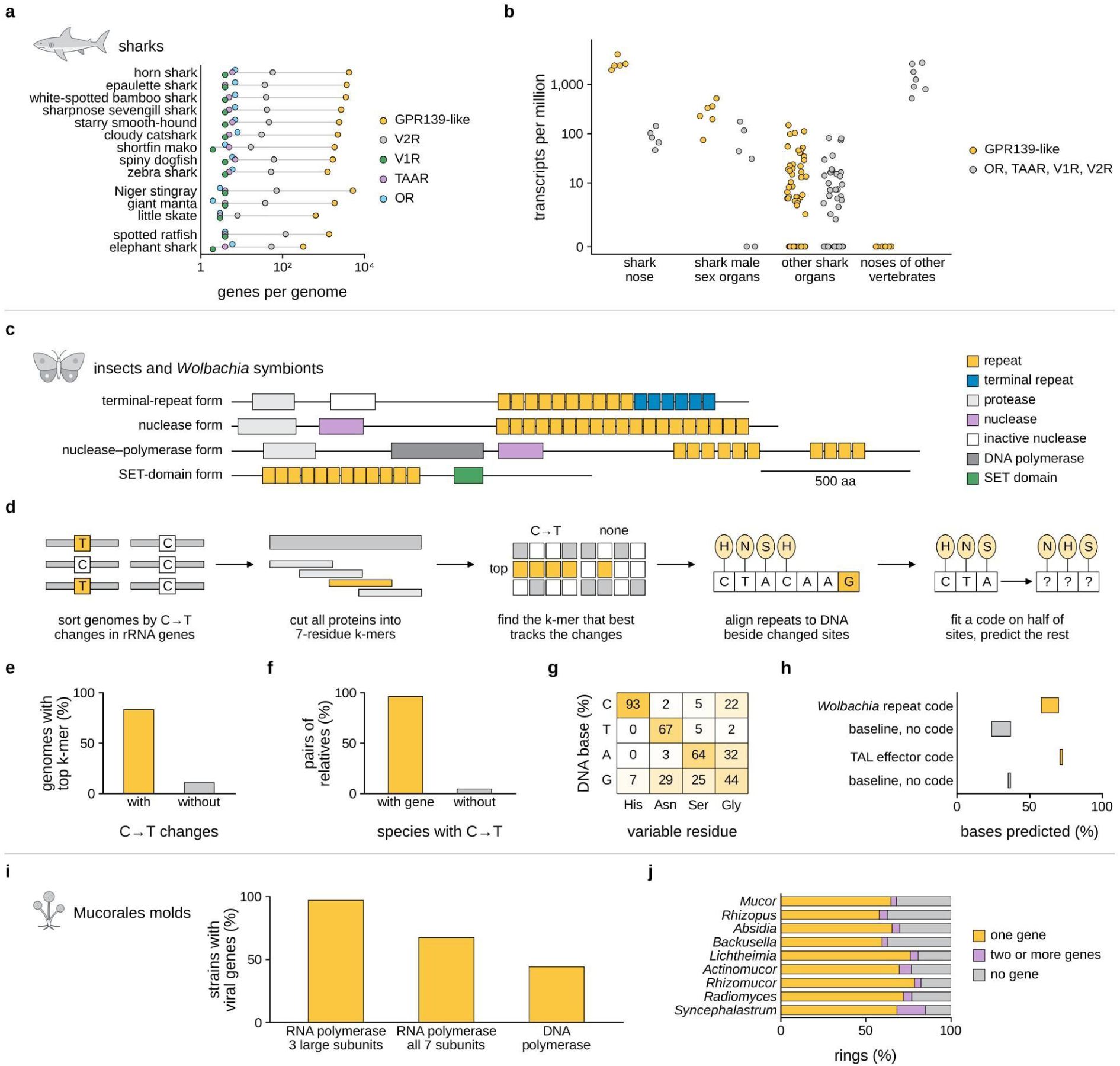
Further evidence for shark receptors, *Wolbachia* repeat proteins, and ring swarms. **(a)** Intact receptor genes per genome, by family. **(b)** Expression of GPR139-like genes and the four known olfactory receptor families. Points, samples. **(c)** Representative *Wolbachia* repeat proteins of each form, to scale. **(d)** Schematic of the k-mer search and code inference. Gold G, base paired with the changed C. **(e)** Genomes that encode the top-ranked k-mer. **(f)** Pairs of related moth and butterfly species in which only one has C-to-T changes. **(g)** Bases aligned to each variable residue. **(h)** Accuracy on held-out bases. Bars, range over splits. **(i)** Viral polymerase genes in strains with ring swarms. **(j)** Gene content of rings, by host genus.

## Supplementary Note 1. Description of VIA-align

Protein structure is conserved longer than sequence, so structural alignment can relate proteins whose sequences no longer resemble each other. Predicted structures, however, are whole chains in which a shared domain may make up a small part of each protein. Programs that superpose whole chains, such as TM-align^70^, often lose a domain that is embedded in a long chain. DALI^66,67^ instead compares the pattern of distances between residues in each protein and scores domain-sized pieces separately, so it can find a shared domain inside a long chain, but it is too slow to compare millions of structures all-by-all. Foldseek^69^ reaches this scale by encoding structures as strings of letters, but it finds fewer distantly related pairs than DALI (Supplementary Fig. 3b-c). VIA-align was built to apply the comparison of DALI at the scale of the AlphaFold Database (Supplementary Fig. 3a).

VIA-align works in three steps. First, a small neural network describes each residue by its amino acid and surrounding backbone, and chains that share similar residues in the same order are ranked as candidate pairs. Second, each pair is aligned on its own, without comparing amino acids. Both chains are split into compact pieces, and the pair is scored by its best-matching pieces, so that a shared domain is judged at its own size. Third, each alignment is refined from starting points suggested by other structures. If A aligns with B and B aligns with C, the path through B proposes how A aligns with C. Such paths also add pairs during the search. The Claude agents that built the program proposed its name for this step, in which A is aligned to C via B.

Given only two chains, VIA-align uses the second step alone. It then finds about as many shared domains as DaliLite, including domains embedded in long chains, in several hundred-fold less computing time (Supplementary Fig. 3c-d,j-k). On the 248 hard pairs never met in development, it led DaliLite by 2.3 points (95% interval, −4.4 to 10.4). As a search, it also draws on the other structures in the set and ranks more relatives above the first false hit (Supplementary Fig. 3f). As a result, the rank and alignment of a pair depend on the set that is searched. The search score was also fitted on cataloged protein families. The all-by-all comparison stores which residues align in every hit, which links unannotated proteins to characterized ones residue by residue.

